# Complex shape and complex-leaflet contact angle influence the curvature generation capability of caveolin-1

**DOI:** 10.64898/2026.11.29.769977

**Authors:** Ke Xiao, Leon Bergner, Karan Sharma, Melanie D. Ohi, Anne K. Kenworthy, Sebastian Aland, Milka Doktorova, Padmini Rangamani

## Abstract

Human caveolin-1 (*Hs* CAV1), a membrane protein required for the formation of caveolae, ∼50-100 nm invaginations of the plasma membrane, forms disc-shaped oligomeric complexes that embed in and displace lipids within one membrane leaflet. Cryo-electron microscopy (cryo-EM) structures of caveolin complexes from human, *Strongylocentrotus purpuratus*, and *Salpingoeca rosetta* showed that all three form oligomeric discs. However, only *Hs* CAV1 induces membrane curvature, raising the question of why insertion of some caveolin complexes bends membranes while the insertion of others does not. Here, we develop an elastic continuum model to investigate how complex geometry and the angle at which the surrounding membrane leaflet meets the rim of the caveolin disc influences membrane deformation. The model predicts that the membrane deformation profile depends on complex shape and this protein-membrane contact angle, whereas hydrophobic mismatch primarily affects local leaflet compression or stretching. Molecular dynamics simulations of human, *S. purpuratus*, and *S. rosetta* caveolin complexes support the prediction that differences in complex geometry and the contact angle of the membrane at the disc rim can explain their differing abilities to deform membranes. Contact angles measured from two-dimensional cryo-EM averages of *Hs* CAV1 complexes embedded in membranes agree with those predicted by simulations. Together, our theoretical, computational, and experimental analyses suggest that whether a caveolin complex bends the membrane depends on both its geometry and the orientation of the surrounding leaflet at the complex rim. These findings suggest a mechanism for membrane curvature generation by proteins embedded in membranes.

**Significance Statement:** Caveolae are small, flask-shaped invaginations of the plasma membrane involved in mechanosensing, signaling, endocytosis, and membrane homeostasis. Human caveolin-1 (*Hs* CAV1) is essential for their formation, but how it bends membranes remains unclear. Although human, sea urchin, and choanoflagellate caveolins all form disc-shaped complexes, only the *Hs* CAV1 complex induces membrane curvature, raising a central question: why does only one of these complexes bend membranes? Combining continuum modeling, molecular dynamics simulations, and experimental measurements, we find that membrane bending depends on complex geometry and the angle at which the surrounding membrane leaflet meets the rim of the disc. These findings help explain why caveolin complexes with similar overall architectures differ in their ability to bend membranes.

## Introduction

Caveolae are nanoscale invaginations of the plasma membrane present in many cell types, including endothelial cells, adipocytes, fibroblasts and muscle cells (*1*–*9*). Transmission electron microscopy (TEM) shows that typical caveolae are bulb-shaped invaginations ∼ 50–100 nanometers (nm) in diameter, with a narrow neck connecting each structure to surrounding plasma membrane (*10*–*12*). Since their discovery in the 1950s (*13, 14*), numerous studies have focused on investigating the structure and the function of these highly curved membrane regions (*15*–*17*). These studies have shown that caveolae serve as platforms for signaling molecules and enzymes (*18*–*20*) and participate in endocytosis, transcytosis, as well as lipid and cholesterol homeostasis (*18*–*28*). They also contribute to mechanosensation (*24, 29, 30*) and to the regulation of membrane tension, serving as membrane reservoirs that accommodate increased tension during cell stretching (*2, 21, 28, 31*). Loss of caveolae is associated with defects in lipid uptake, abnormal blood vessel function, and pulmonary hypertension (*8, 21*), highlighting their physiological importance and relevance to disease.

Caveolae biogenesis requires caveolin and cavins. Caveolin is an integral membrane protein that organizes into oligomers capable of generating membrane curvature (*32*), while cavins, which also form oligomers, assemble into a protein coat that interacts with the membrane-embedded caveolin. Studies have shown that the absence of caveolin-1 (CAV1) or cavin1 leads to a loss of caveolae (*21, 32*–*35*). Caveolin is thought to drive membrane curvature while the cavin coat stabilizes the caveolar membrane invagination. Notably, caveolins can induce membrane curvature in the absence of cavins (*36*–*42*), making them a central focus of research into caveolae formation. Mammals express three caveolin family members, CAV1, CAV2, and CAV3. All three are monotopic integral membrane proteins with similar membrane topology and domain organization (*2, 43*–*45*), but CAV1 is the best-studied member (*46*). Sequence analysis and truncation studies identified domains within *Hs* CAV1 required for its oligomerization and function. These include an unstructured N-terminal domain (residues 1-60) (*47, 48*), an oligomerization domain (OD, residues 61-101), a highly conserved signature motif (SM, residues 68-75), a scaffolding domain (SD, residues 82-101), and intramembrane domain (IMD, residues 102-134) (*49, 50*). Based on these and biophysical analyses, the IMD was proposed to form a hydrophobic *α*-helical “hairpin” that inserts into the lipid bilayer leaving the N- and C-termini exposed to the cytoplasm (*6, 46, 51*– *55*). This arrangement was proposed to drive membrane curvature through a “wedging” model.

However, recent structural studies have challenged this understanding of caveolin architecture and, in turn, the longstanding “wedging” model of caveolae biogenesis. Cryo-electron microscopy (cryo-EM) structures of caveolins from humans (*Hs*), *Strongylocentrotus purpuratus* (*Sp*), and *Salpingoeca rosetta* (*Sr*), together with AlphaFold (AF) predictions for additional caveolins, showed a conserved structural organization across evolution consisting of 11 protomer oligomeric assemblies that form amphipathic discs surrounding a central hydrophobic *β*-barrel (*56*–*59*). Spiraling *α*-helices form the disc, which is flat in the *Hs* CAV1 complex, but slightly curved in the *Sr* and *Sp* caveolin complexes, bordered by a thicker outer rim (Fig. 1A-C). The *Hs* CAV1 disc is ∼ 14 nm in diameter and 3.4 nm thick and contains a hydrophobic outer rim ∼ 2.3 nm deep. The central *β*-barrel is ∼ 2.8 nm wide (*56, 57*). Notably, the domain boundaries inferred from earlier mutational and deletion studies do not align with the structural features resolved in the cryo-EM maps (*60*).

**Figure 1:**
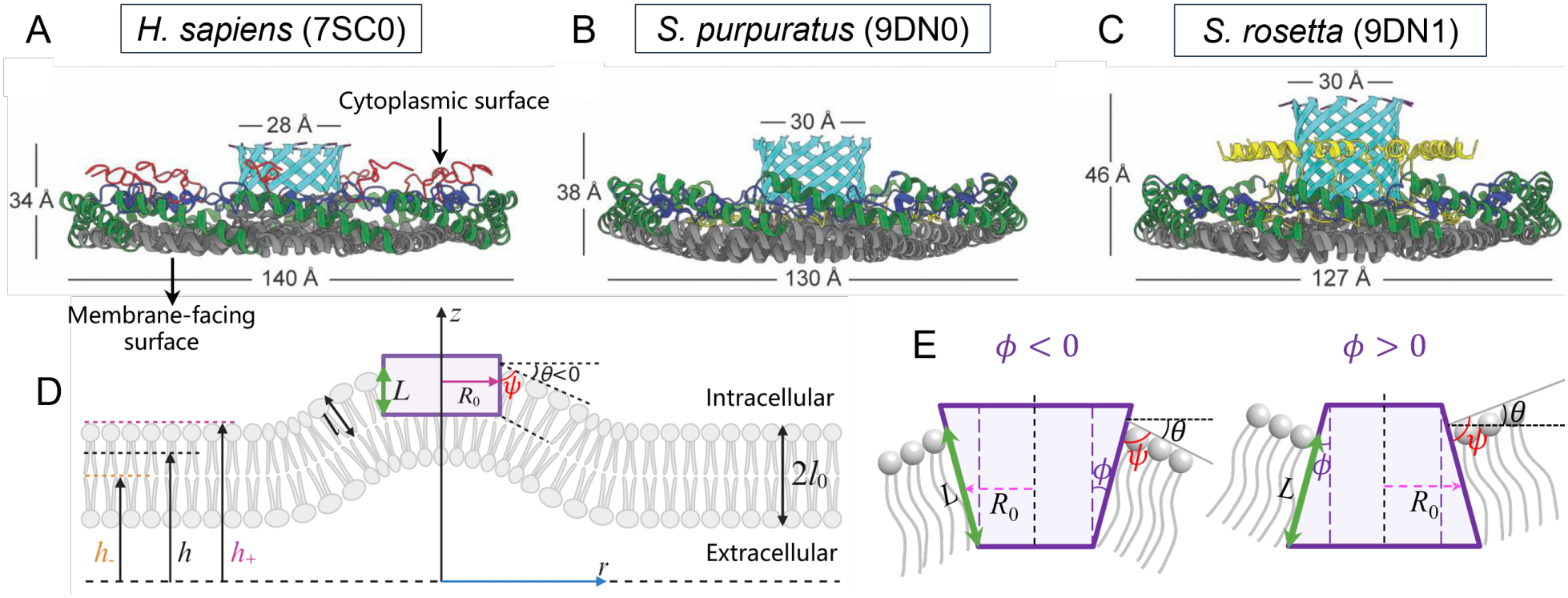
Caveolin complex architecture and parameters continuum model of membrane deformation. (A-C) Cryo-EM structures of detergent-solubilized caveolin complexes from (A) Human (*Hs*; PDB 7SC0), (B) *Strongylocentrotus purpuratus* (*Sp*; PDB 9DN0), and (C) *Salpingoeca rosetta* (*Sr* ; PDB 9DN1). Grey: spoke region; Green: scaffolding domain; Blue: hook structure; Red: pin motif; Cyan: *β*-strand; Yellow: N-terminal domain. (D) Schematic of a locally deformed lipid bilayer induced by flat disc-shaped *Hs* CAV1 complex of radius *R*_0_. The complex embeds in the proximal (cytoplasmic) leaflet, displacing phospholipids from that leaflet. The system is assumed to be radially symmetric, with the complex placed on the centerline of a cylindrical system with radial coordinate *r*. The heights of the upper and lower surfaces of the proximal leaflet are denoted by *h*_+_ and *h*_−_, respectively. The height of the leaflet mid-surface above a reference plane is denoted by *h*, and the leaflet thickness is *l* = *h*_+_ − *h*_−_. (E) Schematic cross-section of a conical-shaped *Hs* CAV1 complex, represented by a trapezoid and characterized by the conical angle *φ*. The contact angle *ψ* is formed between the lipid leaflet and the complex surface. The membrane slope angle *θ* is defined as the angle between the tangent to the membrane surface and the horizontal direction.

How this disc-like architecture generates membrane curvature remains unclear. The hydrophobic surface of the disc, the position of the surrounding detergent micelle in detergent-solubilized structures, and the placement of the *Hs* CAV1 complex within the membrane in a cryo-EM structure support a model in which caveolin complexes embed deeply into the lipid bilayer, displacing lipids from the cytosolic leaflet and placing their hydrophobic face in contact with the phospholipid tails of the extracellular leaflet (*41, 56, 57, 61*–*63*). However, cryo-electron tomography (cryo-ET) and molecular dynamics (MD) analyses show that *Hs* CAV1 complexes bend membranes, while the structurally similar *Sp* and *Sr* caveolin complexes do not bend membranes under the conditions examined (*63*). Thus, a shared disc-shaped architecture and the ability to embed in membranes, on their own, are insufficient to explain membrane bending.

Unlike classical membrane-remodeling mechanisms involving protein scaffolds (*64*) or intrinsically curved, crescent-shaped proteins that impose their shape on the membrane (*65*–*69*), caveolin-mediated membrane bending cannot be readily explained by a fixed, curved protein architecture. Although detergent-solubilized *Hs* CAV1 complexes form relatively flat discs, cryo-EM analysis of membrane-embedded complexes reveals a funnel-shaped conformation (*63*). MD simulations also predict that the *Hs* CAV1 complex can adopt a conical conformation (*70*–*73*), and AF-based predictions similarly suggest that its membrane-facing surface curves inward toward the center of the complex (*58, 74*). Together, these observations raise the possibility that the conformation of the caveolin discs contributes to membrane deformation. However, whether the shape of the disc induces membrane curvature, whether *Hs* CAV1 complexes transition between flat and funnel-shaped states, and whether such transitions contribute to membrane curvature generation, remain unclear.

The surrounding membranes and their interactions with the caveolin complexes are also likely to contribute to membrane curvature. One recent model proposes that an energetic imbalance between lipid-CAV1 and lipid-lipid interactions drives curvature, emphasizing the contribution of the distal leaflet (*62*). In contrast, structural and MD studies suggest that the proximal leaflet, from which phospholipids are displaced as the complex embeds into the bilayer, plays an important role in curvature generation (*61, 63*). The contrasting membrane-bending behaviors of the *Hs* CAV1 complex and the *Sp* and *Sr* complexes provide a potential clue to this mechanism. These differences have been attributed to distinct interactions between residues at the rim of the disc and lipids in the cytosolic leaflet (*63*), suggesting that rim amino acid composition may help explain why structurally similar discs differ in their ability to deform membranes. When combined, these findings point to a complex interplay between the conformation of the caveolin disc, the composition of the amino acids that form the rim of the disc, and lipid-protein interactions to generate membrane curvature (*61*–*63*). However, a detailed biophysical framework that integrates these contributions and explains why some caveolin discs bend membranes while others do not is still lacking. Such a framework is needed to explain and predict how caveolin complexes generate membrane curvature and contribute to cellular functions, such as caveolae biogenesis.

Here, we develop a continuum theoretical model to investigate how the *Hs* CAV1 complex interacts with the lipid bilayer and generates membrane curvature. Consistent with previous observations, our results show that the membrane deformation profile produced by a single complex depends on protein-lipid interactions at its rim. We further show that disc geometry and the contact angle between the complex and the surrounding proximal leaflet determine the direction of membrane bending. Model predictions agree with MD simulations and are consistent with cryo-EM data (*63*), highlighting how complex geometry and interactions with the proximal leaflet govern membrane curvature generation.

## Model Development

### Geometric description

To investigate how membrane embedding and interactions at the rim of the caveolin disc contribute to membrane deformation, we developed a continuum biophysical model that accounts for the elastic deformation energy of the lipid bilayer. We first consider a flat, disc-shaped *Hs* CAV1 complex of radius *R*_0_, embedded in the proximal (cytoplasmic) leaflet and displacing lipids from that leaflet, consistent with structural and MD observations (*61, 63*). This geometry provides a baseline for examining membrane deformation without imposing curvature on the complex itself. For simplicity, we represent the complex as a solid disc, without explicitly accounting for the central cavity formed by the *β*-barrel. We describe membrane deformation using two independent modes: local thickness deformation and vertical displacement of the leaflet mid-surface associated with bending. We assume that thickness deformation occurs only in the proximal leaflet, while the distal (extracellular) leaflet maintains a constant thickness and follows the mid-surface profile. To characterize the lipid monolayer profile of the proximal leaflet surface, we use a Monge gauge parameterization, in which surface height is expressed as a function of in-plane position (Fig. 1D). The vertical displacements (along the *z*-axis) of the upper and lower interfaces of the proximal leaflet induced by the *Hs* CAV1 complex are given by *h*_+_(***r***) and *h*_−_(***r***), respectively (Fig. 1D). Throughout this work, superscripts + and − identify variables associated with the upper and lower interfaces of the proximal leaflet, respectively. Their average *h*(***r***) = (*h*_+_ + *h*_−_)*/*2 is defined as the mid-plane displacement of the proximal leaflet. The quantity ***r*** = (*x, y*) refers to the 2D position with the origin at the complex center. We denote the radial coordinate about the complex center by *r*. We also introduce the local thickness deformation of half of the proximal leaflet, which is defined as one-half the difference between the monolayer thickness and the equilibrium thickness, i.e., *u*(***r***) = [(*h*_+_ − *h*_−_) − *l*_0_]*/*2, where *l*_0_ is the equilibrium thickness of the unperturbed monolayer. We assume that the *Hs* CAV1 complex inserted in the membrane at *r* = *R*_0_ induces the proximal leaflet thickness *l*(*r* = *R*_0_) = *L* = *h*_+_(*r* = *R*_0_) − *h*_−_(*r* = *R*_0_), where *L* is also referred to as the hydrophobic thickness of the complex at its rim. Thus, *u*(***r***) and *h*(***r***) are two independent modes and are referred to as the thickness deformation field and the average position of the top and bottom interfaces of the proximal leaflet.

### Energy of caveolin-induced membrane deformation in lipid bilayers

Assuming that the membrane undergoes only small deviations with respect to its planar state and following the distortion energy of a bilayer membrane, the deformation free energy of the proximal leaflet is written in terms of *u* and *h* as follows (*75*–*79*):

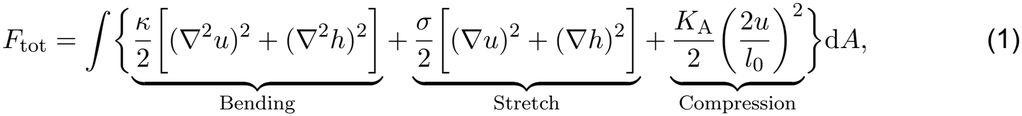

where *κ* is the bending modulus, *σ* is the membrane tension, and *K*_A_ is the compression modulus or stiffness associated with thickness deformation. The first term accounts for the energetic cost of membrane bending. The second term characterizes the stretch of the membrane due to changes in the surface area. We assume that the compression energy grows quadratically in the strain as the leaflet thickness deviates from its preferred equilibrium length *l*_0_, where the strain is calculated as [(*h*_+_ − *h*_−_) − *l*_0_]*/l*_0_ = 2*u/l*_0_. Thus, we have the compression energy density given by the last term which describes the membrane compression-expansion due to changes in the leaflet thickness.

### Euler-Lagrange equations and boundary conditions

Next, we determine the equilibrium membrane shape for which the total free energy *F*_tot_ adopts its minimal value. A standard functional differentiation of *F*_tot_ with respect to *u* and *h* yields the following decoupled Euler-Lagrange equations:

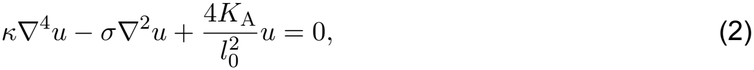

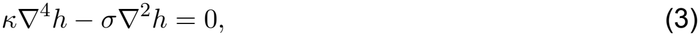

The minimization was subjected to the following boundary conditions. For the boundary conditions at the interface *r* = *R*_0_, we assume a fixed membrane thickness that is prescribed by *L*. Then the boundary condition for the thickness perturbation at the interface is given by

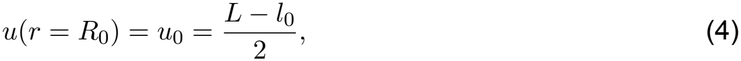

where *L* − *l*_0_ is called the hydrophobic mismatch. We also set the contact slope at the CAV1-membrane contact surface as 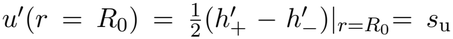 and 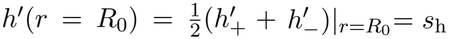, where the prime denotes the derivative with respect to *r*. If we further assume that the top and bottom interfaces of the proximal leaflet have the same slope at the boundary, then 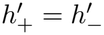, which results in

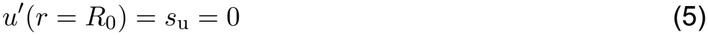

and

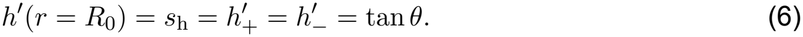

Here, the slope is characterized by the angle *θ*, which is the angle between the tangential and horizontal directions, as shown in Fig. 1D. Assuming that the proximal leaflet at the complex surface forms a contact angle *ψ*, the slope angle, *θ*, can be expressed as 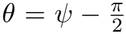. When the complex adopts a conical shape, its deviation from a cylindrical geometry is characterized by the conical angle, *ϕ*, of the conical surface relative to the cylinder axis (Fig. 1E). This angle is motivated by the observation that rim geometries observed in the detergent-solubilized structures differ among caveolin complexes, potentially reflecting differences in their membrane-associated conformations. We define the sign of *ϕ* such that *ϕ* < 0 and *ϕ* > 0 correspond to cones with their smaller ends pointing downward and upward, respectively. In this case, the slope angle *θ* depends on both the contact angle *ψ* and the conical angle *ϕ* through the relationship 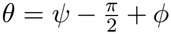. Note that we omit lipid tilt energy to avoid resolving the full lipid orientation field.

At *r → ∞*, following from the requirement that the bilayer is unperturbed, we thus have the four conditions:

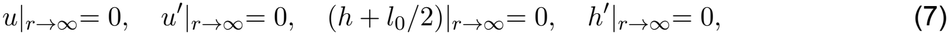

where *l*_0_*/*2 is added in the third condition to set the top interface of the proximal leaflet as the reference level. The decay condition at infinity eliminates all but a single mode in the solution space; therefore, Eq. (3) only requires a single boundary condition at *r* = *R*_0_. Letting 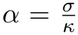 and 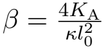 , Eqs. (2) and (3) become

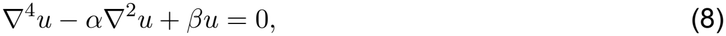

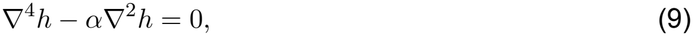

Assuming cylindrical symmetry, the solutions of Eqs. (2) and (3), subject to the corresponding boundary conditions of Eqs. (4)-(7), are given by

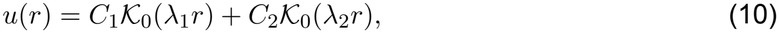

and

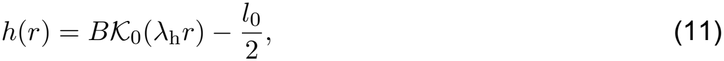

where

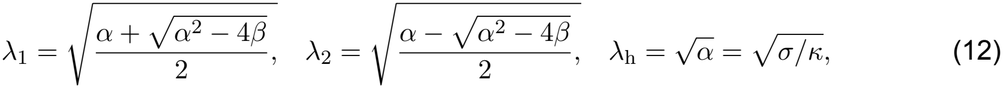

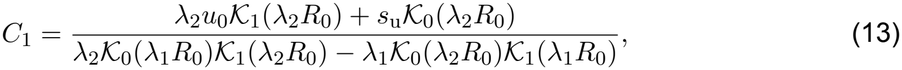

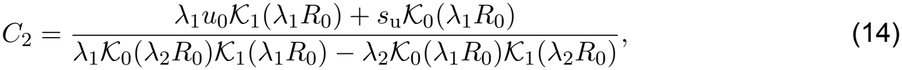

and

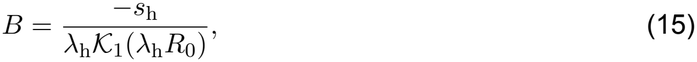

where *K*_0_ and *K*_1_ are modified zero- and first-order Bessel functions of the second kind.

### Numerical implementation

Based on Eqs. (10) and (11), the characteristics of the *Hs* CAV1 complex-induced thickness perturbation profile are determined by the boundary conditions which depend on the parameters *L, ψ*, and *ϕ*. To determine the equilibrium profile of the membrane, we solve the equilibrium equations for a given set of boundary conditions. The values of the parameters used in the model are summarized in Table S1 unless otherwise specified.

## Results

### *Hs* CAV1 complex induces membrane curvature

To determine the contribution of the *Hs* CAV1 complex-leaflet contact angle to membrane deformation, we first considered a cylindrical inclusion embedded in the proximal (cytoplasmic) leaflet. This geometry represents a flat disc that interacts with lipids both at its rim in the proximal leaflet and across its hydrophobic face in the distal (exoplasmic) leaflet. This roughly maps to the dimensions of the *Hs* CAV1-complex disc which is ∼ 14 nm in diameter, including its rim. Using the elastic membrane model, we calculated membrane height profiles for a range of contact angles *ψ* (Fig. 2). For a contact angle of *ψ* = *π/*3, Fig. 2A shows that the complex induces a deformation with the membrane bending into the cytoplasm. Examining the height profile of the top interface of the proximal leaflet (*h*_+_), the magnitude of the induced membrane protrusion is approximately 1 nm. Here, the induced membrane protrusion is defined as the displacement of *h*_+_. Upon further increasing *ψ* to *ψ* = *π/*2, for which the leaflet surface is normal to the interface of the *Hs* CAV1 complex, we note that the height perturbation vanishes (*h* = 0) and only the thickness deformation remains (Fig. 2B). When *ψ* exceeds *π/*2, however, the direction of the induced membrane deformation reverses. For example, at *ψ* = 2*π/*3, the membrane bends away from the cytoplasmic leaflet (Fig. 2C), in contrast to the inward deformation observed for *ψ* < *π/*2. For a direct visualization of the resulting membrane morphology, the corresponding proximal leaflet mid-surface profiles (*h*) for these contact angles are shown below each panel.

**Figure 2:**
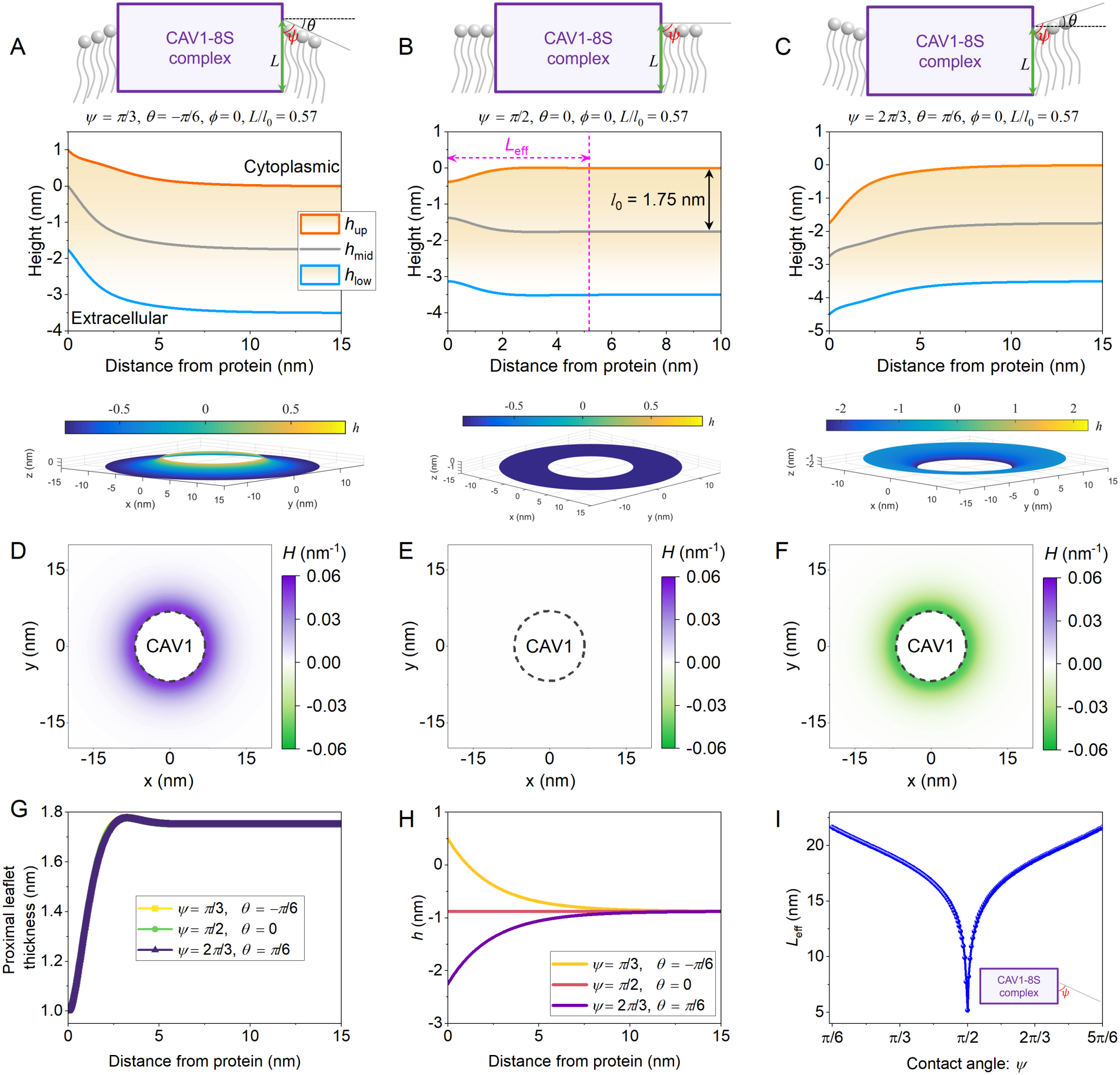
Dependence of the *Hs* CAV1 complex-induced thickness deformations on contact angle. (A-C) Illustrations (top row) and calculated membrane profiles (middle row) for contact angles (A) *ψ* = *π/*3, (B) *ψ* = *π/*2, and (C) *ψ* = 2*π/*3, with the hydrophobic thickness at the complex rim fixed at *L* = 1 nm. Profiles show the upper membrane surface, *h*_up_ = *h*_+_, the lower membrane surface, *h*_low_, and the membrane midplane, *h*_mid_ = *h*_−_. Three-dimensional representations of the mid-surface of the proximal leaflet, *h*(*r*), are shown below the corresponding profiles. (D)–(F) Mean curvature maps of the proximal leaflet mid-surface, *h*, for the contact angles shown in A-C, respectively. (G) Proximal leaflet thickness as a function of the radial distance from the complex rim. (H) Proximal leaflet mid-surface displacement, *h*, as a function of radial distance from the complex rim, showing the decay of the deformation away from the inclusion. (I) Propagation length of membrane deformation as a function of contact angle *ψ*.

Next, we determined the magnitude and spatial profile of the curvature induced by the *Hs* CAV1 complex. To investigate how the contact angle *ψ* affects the curvature profile of the proximal leaflet, we calculated the mean curvature map corresponding to each membrane profile shown in Fig. 2A– C, using the mid-surface height *h* of the proximal leaflet. The induced mean curvature is strongest in the vicinity of the protein complex, with its sign determined by the contact angle (Fig. 2D–F). For *ψ* < *π/*2, the mean curvature is positive near the complex and gradually approaches zero with increasing radial distance *r* (Fig. 2D), indicating that the membrane progressively recovers its equilibrium configuration away from the complex. In contrast, for *ψ* > *π/*2, the mean curvature near the complex becomes negative (Fig. 2F), corresponding to a reversal in the direction of membrane bending. Thus, for *ψ* < *π/*2, the *Hs* CAV1 complex induces membrane invagination toward the cytoplasm. The observed curvature of ∼ 1*/*(20 nm) (Fig. 2D), together with the fact that the caveolin complex is considerably smaller than a typical caveola, suggests that packing of caveolin complexes could give rise to membrane structures with curvatures characteristic of caveolae.

We next examined the proximal leaflet thickness as a function of the distance *r* from the complex boundary (Fig. 2G). The membrane thickness profile initially decreases strongly near the complex, then overshoots its unperturbed value *l*_0_ = 1.75 nm, forms a peak, and then decays monotonically towards equilibrium thickness at larger *r*. Since we impose identical slope boundary conditions on the upper and lower interfaces of the cytoplasmic leaflet (i.e., 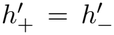), this dictates that thickness deformation *u* is independent of the contact angle *ψ* under the present boundary conditions. Instead, variations in *ψ* affect the height profile *h* of the leaflet midsurface. Note that the appropriate slope boundary condition at the protein-lipid interface remains an open question. Although previous studies have assumed that leaflet surfaces are normal to the protein surface (*77, 80*), here we allow the leaflet surface to deviate from this normal condition to account for the interaction between the proximal lipid leaflet and the *Hs* CAV1 complex.

To further characterize how the contact angle influences the membrane height profile, we therefore examine the mid-surface height *h* of the proximal leaflet as a function of radial distance from the complex boundary (Fig. 2H). We observe a gradual reversal in the direction of membrane protrusion with increasing *ψ*, while membrane height progressively recovers its equilibrium value at sufficiently large distances from the complex. Next, we asked how far the deformation induced by the *Hs* CAV1 complex can propagate laterally into the surrounding membrane. To quantify the spatial extent of membrane deformation, we define an effective propagation (deformation) length, *L*_eff_ , as the distance over which the magnitude of caveolin complex-induced height perturbation remains above a threshold of 10^−3^ nm, i.e., |*h*| *≥* 10^−3^ nm. We then plot *L*_eff_ as a function of *ψ* in Fig. 2I. For *ψ* < *π/*2, the propagation length increases as *ψ* decreases, whereas for *ψ* > *π/*2, it increases with increasing *ψ*. Thus, the magnitude of the complex-induced membrane deformation is correlated with its lateral propagation distance so that stronger deformations extend farther into the surrounding membranes. Note that the effective propagation length defined here differs from the characteristic decay length of the model solution, 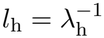, defined in Eq. (12). The characteristic decay length is set solely by the membrane bending rigidity and tension and therefore remains unchanged when these membrane properties are held fixed. *L*_eff_ on the other hand depends on the deformation amplitude and the threshold used to define it, and thus varies with the complex-leaflet contact angle and complex shape. Taken together, these results show that the *Hs* CAV1 complex can induce substantial local membrane deformation and generate pronounced membrane curvature in its vicinity as a function of the contact angle *ψ*. The resulting perturbation can propagate laterally over distances that exceed the characteristic dimensions of the protein complex itself.

### Hydrophobic thickness contributes to local membrane thickness deformation and curvature induction

While all structures of caveolin complexes resolved by cryo-EM to date are 11-mers (*56, 57, 60*), AF predictions suggest that *Hs* CAV1, as well as other caveolins, may also form assemblies with other oligomeric stoichiometries (*58, 74*). The predicted *Hs* CAV1 10-, 11- and 12-mer complexes have thicknesses of 43 Å, 42 Å, and 42 Å, respectively, which are slightly greater than the experimentally measured thickness of 34 Å for the *Hs* CAV1 11-mer complex (Fig. 1A). Motivated by the variations in the AF predicted structures versus the cryo-EM structure, we hypothesized that the hydrophobic thickness of *Hs* CAV1 complex may also vary. Therefore, we investigated how changing the level of hydrophobic thickness *L* affects the thickness and curvature profiles of the membrane. We first examine the membrane profiles for three values of *L*, as shown in Fig. 3. For each case, we compute the height profiles of the upper and lower interfaces of the cytoplasmic leaflet and their mid-surface. When the hydrophobic thickness of the complex is smaller than the equilibrium leaflet thickness, i.e., *L* < *l*_0_, Fig. 3A illustrates that the membrane undergoes local thinning and bends toward the *Hs* CAV1 complex. If the hydrophobic thickness of the complex is close to the equilibrium leaflet thickness *l*_0_, the thickness deformation is strongly suppressed and the local thinning effect essentially disappears (Fig. 3B). Nevertheless, the membrane protrusion persists and gradually decays toward the unperturbed state away from the complex. In contrast, when the hydrophobic thickness exceeds the equilibrium leaflet thickness, i.e., *L* > *l*_0_, the leaflet shows thickening near the complex-membrane interface at *r* = *R*_0_ (Fig. 3C). To further quantify this, we determined the change in the thickness profile against the distance from the protein boundary (Fig. 3D). We observed that the thickness perturbation *u* is negative near the complex for *L* < *l*_0_ and positive for *L* > *l*_0_, indicating that a complex with shorter hydrophobic thickness will locally compress the lipid leaflet, whereas a longer hydrophobic thickness induces local leaflet stretching. Again, in both cases, *u* exhibits a nonmonotonic behavior and recovers the equilibrium state far away from the complex. The inset of Fig. 3D shows the dependence of the amplitude of thickness change on *L*, where the amplitude is defined as the absolute value of *u* at the complex-membrane interface. The dashed line at *L* = *l*_0_ separates the compression and stretching regimes. As expected from our modeling assumptions, the membrane locally adjusts its thickness to accommodate the hydrophobic mismatch between the complex and the surrounding lipid leaflet: complexes with *L* < *l*_0_ compress the lipid leaflet, while complexes with *L* > *l*_0_ stretch it. By construction of the model, changes in *L* do not affect the mid-surface height profile of the proximal leaflet (Fig. 3E), since *h* is independent of hydrophobic thickness. Instead, variations in *L* solely regulate thickness deformation *u*. Consequently, the propagation length *L*_eff_ is independent of hydrophobic thickness (see the inset of Fig. 3E). The corresponding mean curvature heatmap of the proximal leaflet mid-surface in the *x*-*y* plane is presented in Fig. 3F. The curvature is strongest in the vicinity of the *Hs* CAV1 complex and gradually decreases with distance from the complex boundary. The overall positive mean curvature indicates that the *Hs* CAV1 complex induces membrane bending towards the cytoplasm, consistent with the height profiles shown in Fig. 3E. Together, our model indicates that changes in the hydrophobic thickness of the *Hs* CAV1 complex primarily regulate the local thickness deformation of the membrane, leading to either leaflet compression or stretching. In contrast, the membrane bending direction and the lateral propagation length of the complex-induced deformation remain insensitive to the hydrophobic thickness. This arises from the decoupling of thickness and height deformations in the model, whereby the thickness field (*u*) depends on the hydrophobic mismatch.

**Figure 3:**
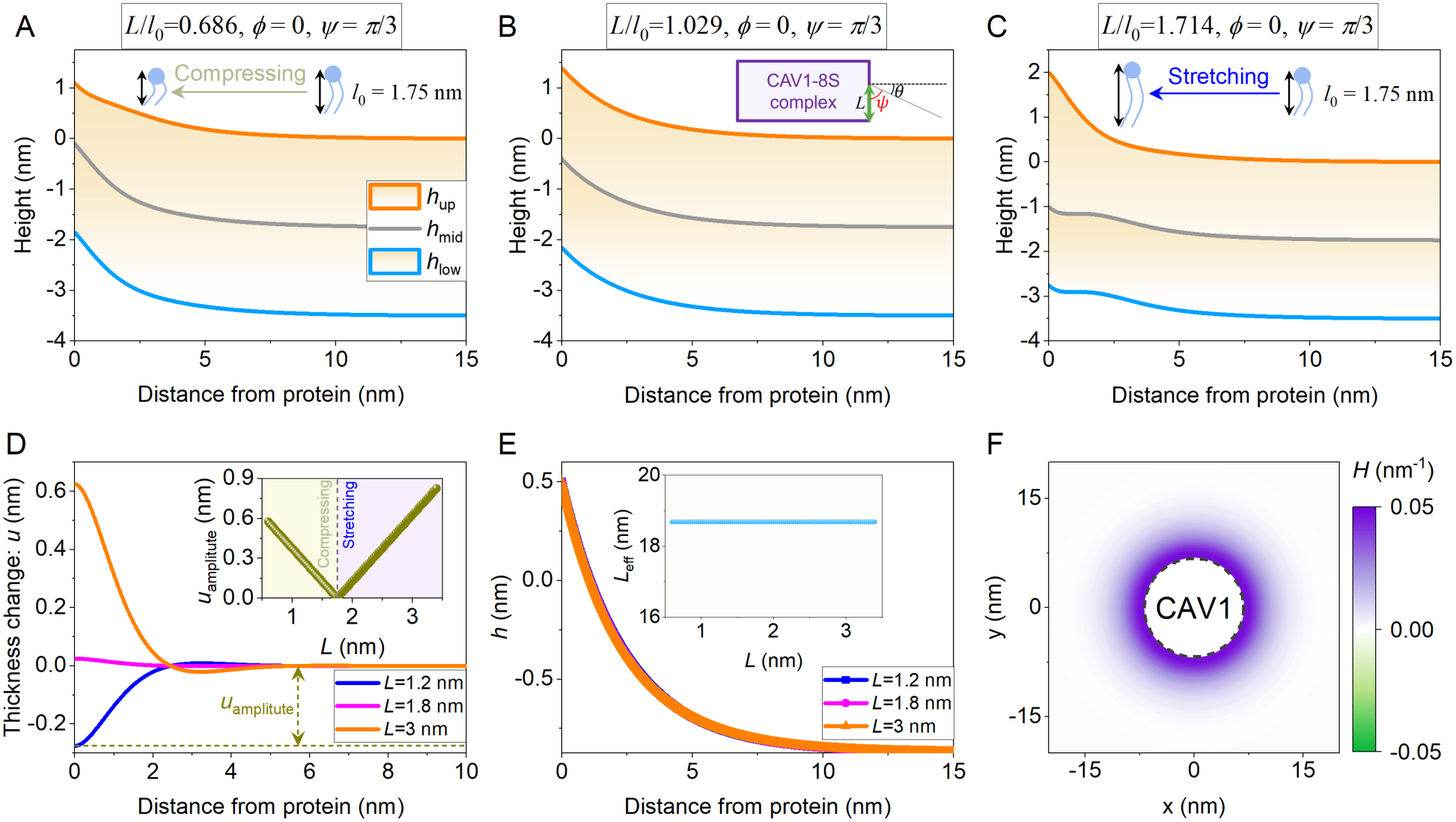
Effect of hydrophobic thickness on *Hs* CAV1 complex-induced thickness deformation. Membrane height profile as a function of the distance from the protein boundary for different hydrophobic thicknesses (A) *L* = 1.2 nm, (B) *L* = 1.8 nm, and (C) *L* = 3 nm. (D) Change in membrane thickness with respect to its equilibrium thickness at three different hydrophobic thicknesses *L*; the inset shows the amplitude of thickness change as a function of hydrophobic thickness. (E) Midsurface height profile *h* of the proximal leaflet versus the radial distance from the protein boundary, with the inset describing the dependence of propagation length *L*_eff_ on hydrophobic thickness *L*. (F) Mean curvature map of the proximal leaflet midsurface *h* in the *x*-*y* plane.

### Induction of curvature by the caveolin complex is shape-dependent

The ability of caveolin complexes to induce membrane curvature cannot be attributed solely to their disc-like shape since only the *Hs* CAV1 complex, and not the *Sr* or *Sp* caveolin complexes, can bend membranes, despite their similar structural architectures (*63*). Interestingly, analysis of the experimentally determined structures reveals that the angle between the rim of the complex and its flat base (i.e., cytoplasmic facing side of the disc) differs markedly for *Hs* CAV1 (-14.5°) compared with the *Sp* (-1.9°) and *Sr* (0.8°) caveolin complexes (Table 1). This prompted us to investigate the role of complex shape on membrane curvature generation.

**Table 1.** Parameter values of conical angle, complex-leaflet contact angle, hydrophobic thickness at the boundary, and proximal leaflet thickness obtained from MD simulations for the static PDB structure.

| Parameter | *Hs* CAV1 complex | *Sp* caveolin complex | *Sr* caveolin complex |
|---|---|---|---|
| Conical angle: *ϕ* (°) | -14.5 ± 3.4 | -1.9 ± 4.1 | 0.8 ± 3.1 |
| Contact angle: *ψ* (°) | 80.1 ± 3.5 | 100.8 ± 5.2 | 92.2 ± 3.5 |
| Slope angle: *θ* (°) | -24.4 ± 0.8 | 8.9 ± 3.2 | 3.0 ± 1.7 |
| Hydrophobic thickness: *L* (nm) | 1.18 ± 0.03 | 1.63 ± 0.02 | 1.70 ± 0.01 |
| Proximal leaflet thickness: *l*<sub>0</sub> (nm) | 1.694 ± 0.005 | 1.694 ± 0.005 | 1.694 ± 0.005 |

To do this, we focused on studying the effect of changes in the conical angle of a trapezoid-shaped inclusion on membrane deformation. First, we consider a downward-pointing conical complex with *ϕ* = − *π/*4 embedded in the proximal leaflet, assuming that the leaflet surface is normal to the complex surface at the interface, i.e., *ψ* = *π/*2. As shown in Fig. 4A, the downward conical complex causes membrane bending into the cytoplasm, with the cytoplasmic leaflet surface reaching its maximum height at the complex-membrane interface (*r* = *R*_0_) and then decreasing monotonically toward the unperturbed state with increasing *r*. As *ϕ* increases to zero, the shape of the complex becomes a disc. In this case, the membrane exhibits merely a thinning deformation near the complex-membrane interface, arising from the hydrophobic thickness *L* < *l*_0_ (Fig. 4B). In contrast, an upward-pointing conical complex with *ϕ* = *π/*4 induces membrane bending in the opposite direction, with the membrane deforming away from the cytoplasm towards the extracellular side (Fig. 4C). Collectively, the three conical geometries give rise to distinct membrane deformation profiles, suggesting that changes in complex shape can substantially alter both the direction and magnitude of curvature generation.

**Figure 4:**
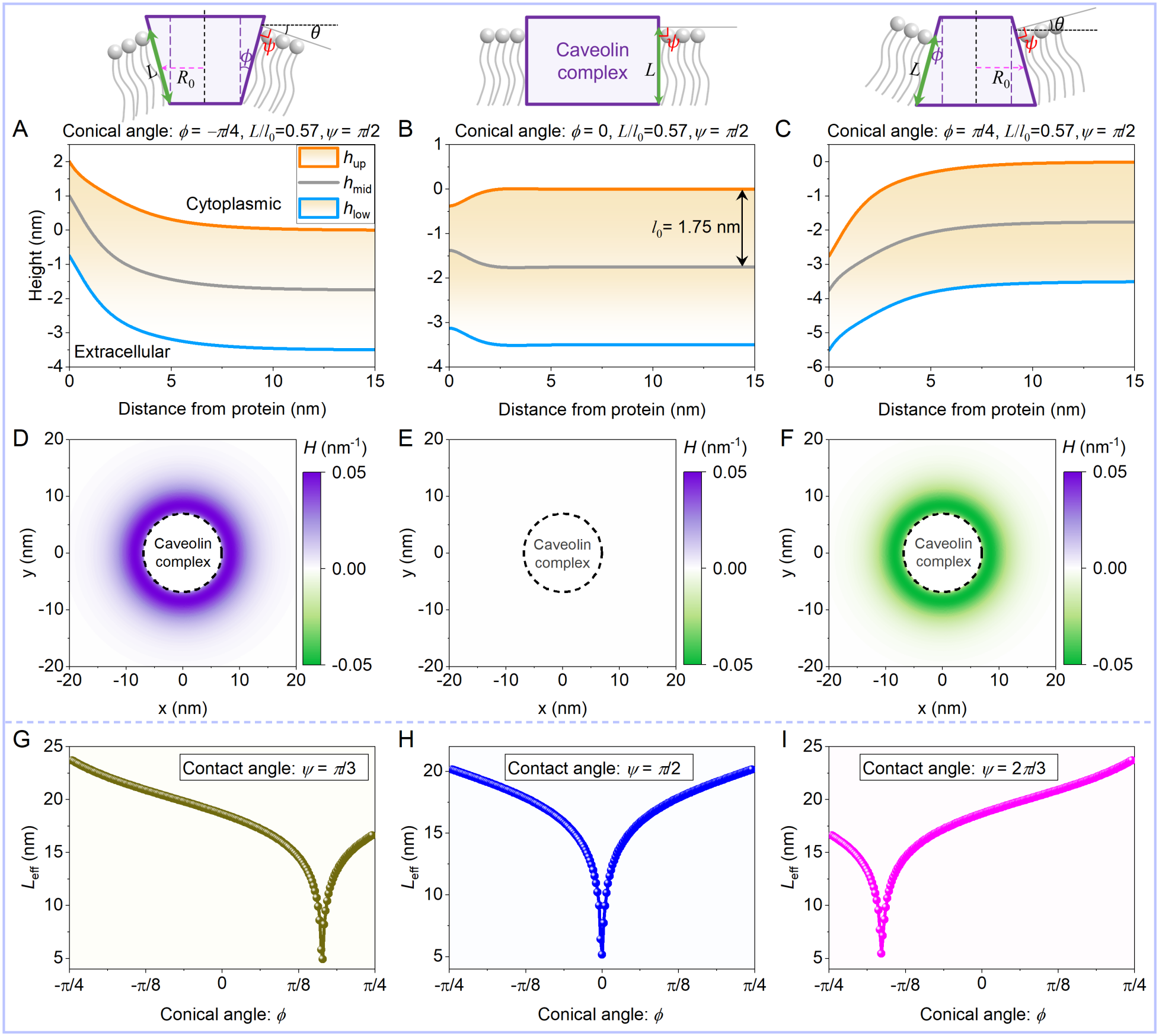
Dependence of membrane deformation on disc shape. Membrane profiles versus the radial distance from the protein boundary for conical complexes characterized by angle (A) *ϕ* = − *π/*4, (B) *ϕ* = 0, and (C) *ϕ* = *π/*4, respectively. (D)–(F) Contour plot of mean curvature along the mid-surface *h* profile of the proximal leaflet corresponding to the three conical angles shown in (A)–(C). The dependence of propagation length on conical angle *ϕ* for different contact angles (G) *ψ* = *π/*3, (H) *ψ* = *π/*2, and (I) *ψ* = 2*π/*3.

We also calculated the mean curvature of the mid-surface of the proximal leaflet for the three different conical angles, as shown in Fig. 4D–F. Consistent with Fig. 2D, positive mean curvature corresponds to bending of the proximal leaflet toward the cytoplasmic face (Fig. 4D). Conversely, negative mean curvature corresponds to membrane bending away from the cytoplasmic side (Fig. 4F). The change in the sign of the mean curvature with the conical angle *ϕ* further demonstrates that the geometry of the membrane-embedded complex is related to the direction of the induced membrane bending.

Finally, we asked how the spatial extent of the complex-induced deformation depends on complex shape. We therefore plot the deformation propagation length *L*_eff_ as a function of the conical angle *ϕ* at different values of *ψ*, as demonstrated in Fig. 4G–I. For *ψ* = *π/*2, Fig. 4H shows that the deformation induced by embedded complex propagates over a greater distance as the absolute value of the conical angle increases. Interestingly, the dependence of *L*_eff_ on *ϕ* is symmetric around *ϕ* = 0. For *ψ* = *π/*3 and *ψ* = 2*π/*3, the overall dependence remains similar, but the axis of symmetry 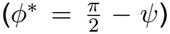 shifts toward positive and negative *ϕ*, respectively. Together, these results demonstrate that membrane deformation induced by the caveolin complex depends not only on the complex shape, characterized by the conical angle *ϕ*, but also on the contact angle *ψ* between the lipid leaflet and the complex interface. The interplay between these two parameters determines the magnitude, direction, and spatial extent of the resulting membrane deformation. This motivated us to further investigate the coupled effects of complex shape and complex-leaflet contact angle on membrane-curvature generation.

### Combined effect of complex shape and complex-leaflet contact angle on local membrane deformation

Motivated by the experimental observations on the differences in the curvature-generation potentials of *Hs, Sp* and *Sr* caveolin complexes, we performed coarse-grained simulations of the three complexes (see SI Appendix, Section 3.1 for simulation details), each embedded in a large single-component model membrane (*63*). Consistent with the cryo-ET data, we saw that only the *Hs* CAV1 complex was able to induce membrane curvature while the other two complexes had minimal effects on bilayer morphology (Fig. 5A-C and (*63*)). Since these simulations provide molecular-level detail on all inter-molecular interactions in the system, we decided to use these trajectories to test the predictions of our continuum model. To this end, we calculated the complex shape (conical angle) and proximal leaflet thickness and contact angle with the complex, for each caveolin complex (Table 1).

**Figure 5:**
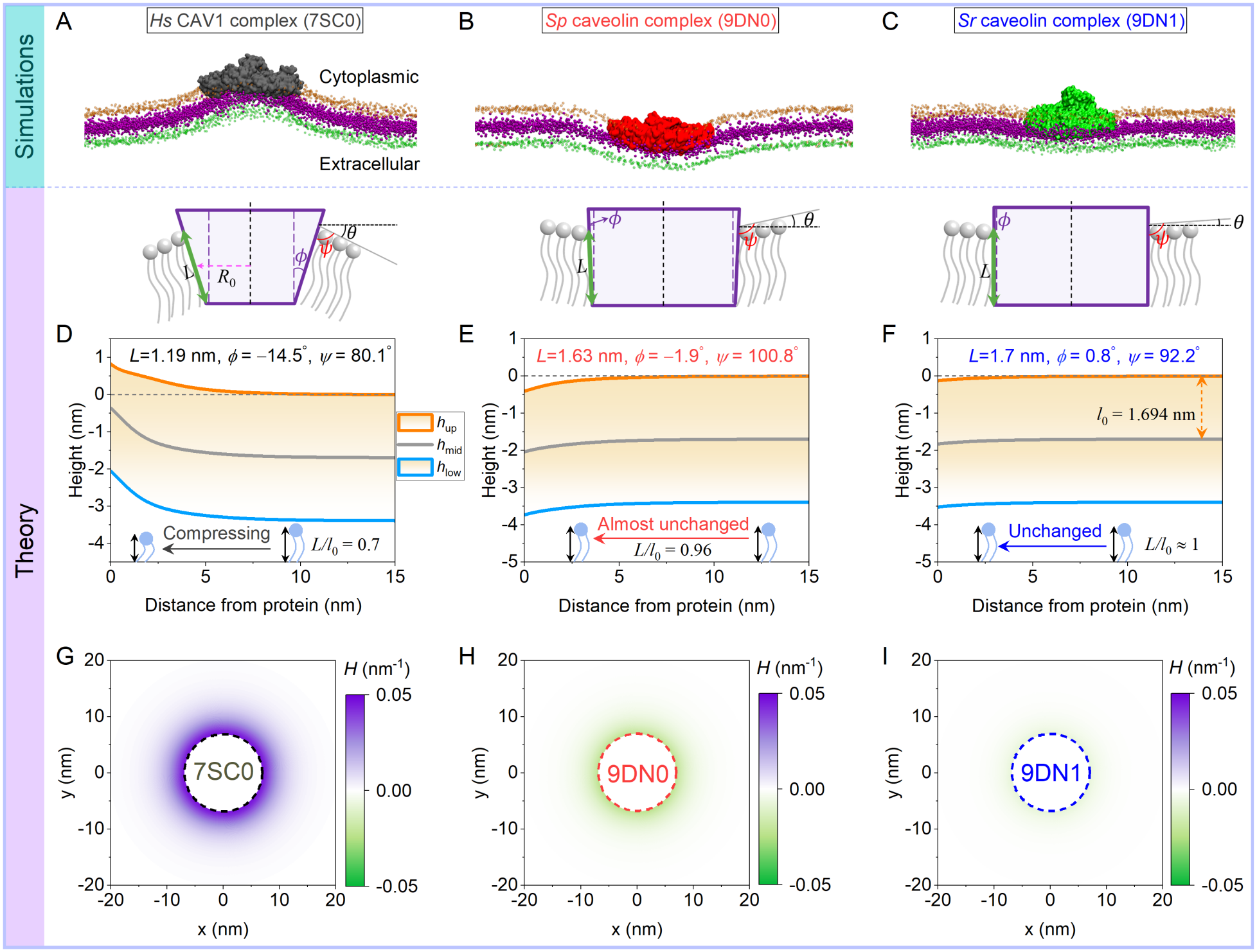
Disc shape recapitulates the distinct membrane-bending capabilities of three caveolin complexes. (A–C) Representative snapshots from MD simulations showing the membrane configurations induced by (A) *Hs* CAV1 complex (7SC0), (B) *Sp* caveolin complex (9DN0), and (C) *Sr* caveolin complex (9DN1), respectively. Upper panel is side view of MD simulations and bottom panel shows schematic of the shape of the disc of each complex embedded in the proximal (cytoplasmic) leaflet. (D–F) Membrane height profiles as a function of the radial distance from the protein boundary predicted by the theoretical model for the three complex variants shown in panels A–C. (G–I) Contour maps of the mean curvature of the proximal leaflet mid-surface *h* corresponding to the three caveolin complexes shown in panels A–C.

Interaction with the bilayer did not significantly change the overall geometry of the complexes. We found larger negative conical angle for the *Hs* CAV1 complex and vanishing or positive angles for the *Sp* and *Sr* caveolin complexes respectively, similar to the experimentally resolved static structures (Table S2). Notably, both the thickness and slope angle of the proximal leaflet at the complex-lipid boundary were distinctly different for the *Hs* CAV1 complex (Table 1) indicating significant thinning of the leaflet in the vicinity of the complex (*63*).

We then used the parameters obtained from the simulation trajectories as boundary conditions in our theoretical model, and calculated the predicted leaflet deformation profiles for each caveolin complex (Fig. 5D-F). We first analyzed the membrane height profiles as functions of radial distance from the protein boundary (Fig. 5D-F). Consistent with the experimental observations, the model predicted pronounced membrane deformation for the *Hs* CAV1 complex (Fig. 5D). In contrast, the *Sp* and *Sr* caveolin complexes induced only weak membrane bending (Fig. 5E) or left the membrane nearly flat (Fig. 5F). Additional membrane height profiles for different combinations of conical angle and contact angle are provided in SI Appendix (Fig. S1). We also calculated the mean curvature of the proximal leaflet mid-surface around each complex (Fig. 5G-I). The *Hs* CAV1 complex generates substantially larger membrane curvature in magnitude than either the *Sp* or *Sr* caveolin complex, as demonstrated in the corresponding curvature maps. Moreover, the sign of the mean curvature differs between the *Hs* CAV1 complex and the *Sp* and *Sr* caveolin complexes, reflecting the distinct directions of membrane bending. Specifically, the *Sp* and *Sr* complexes induce a slight deformation away from the cytoplasmic leaflet, resulting in curvature of the opposite sign. These distinct membrane-bending capabilities captured by our model for the three caveolin complexes using the boundary conditions from the simulations, indicate that curvature generation can be adequately described by the interplay of complex shape and complex-lipid interfacial interactions (e.g., contact angle).

### Comparison between theory, simulation and experiment

To compare the model predictions directly with the MD simulations, we calculated the height of the proximal leaflet as a function of distance from the complex-lipid boundary (Fig. 6A,B). Although the predicted deformation magnitudes differ from those observed in the simulations, the model reproduces the relative ordering of membrane deformation in the three complexes by starting with the structures of the detergent solubilized complexes (*56, 57, 60*). The *Hs* CAV1 complex produces the largest membrane deformation, followed by the *Sp* caveolin complex and then the *Sr* caveolin complex (Fig. 6A,B). This qualitative agreement supports the model’s ability to capture key physical contributions of disk shape to membrane deformation, whereas the quantitative differences indicate that additional factors may be needed to fully reproduce the simulated profiles.

**Figure 6:**
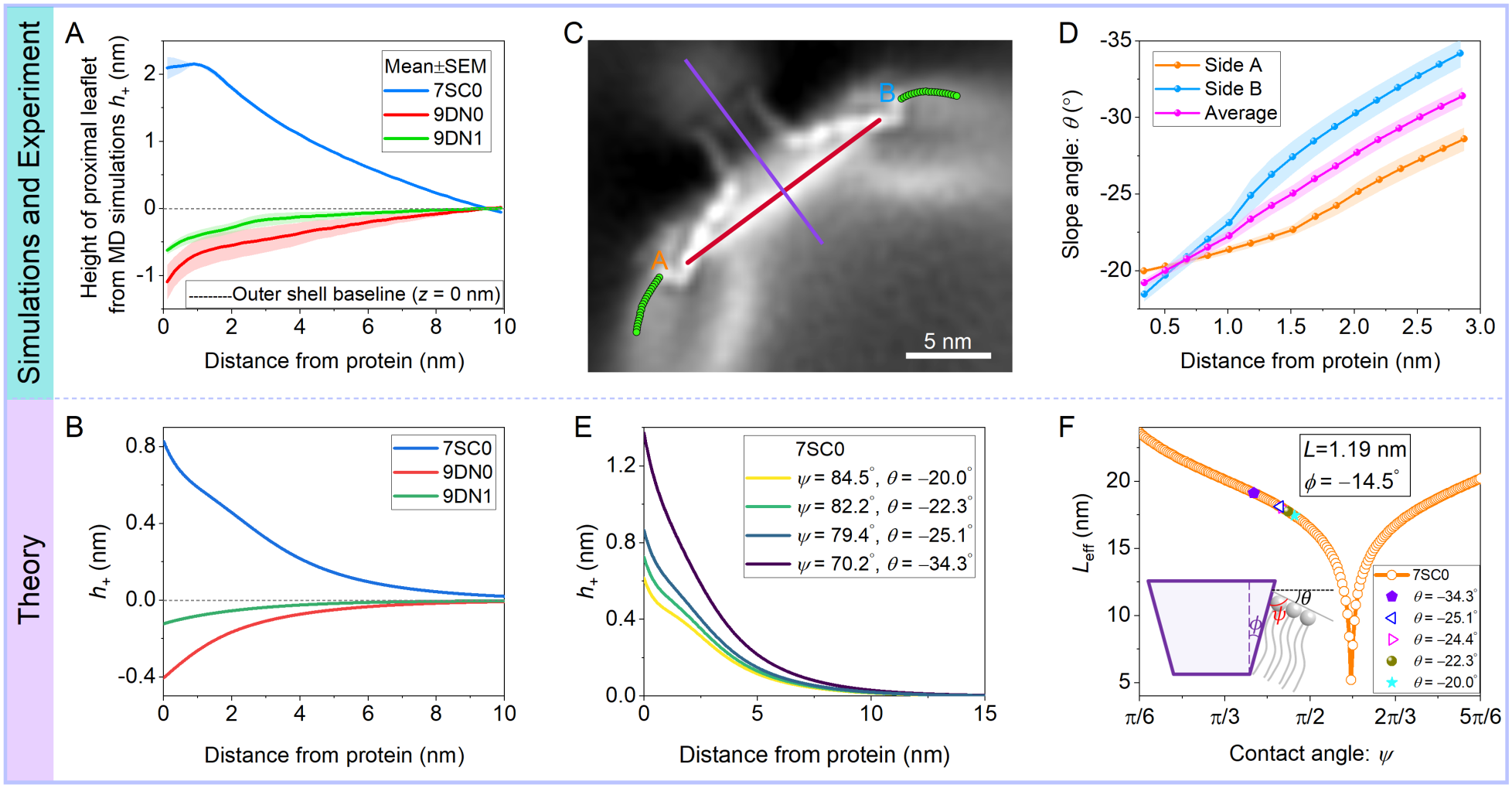
Comparison of membrane height profiles obtained from MD simulations and the theoretical model. (A) Height profile of the proximal leaflet obtained from MD simulations as a function of the radial distance from the protein boundary. (B) Theoretical predictions of the proximal leaflet height profile as a function of the distance from the protein boundary. (C) A representative cryo-EM 2D average of *Hs* CAV1_ext_ embedded in membranes was used to estimate the proximal leaflet slope angle at the rim of the complex. The class average is from Ref. (*63*). The number of particles contributing to 2D class averages is 4828. (D) Membrane slope angle estimated from the cryo-EM 2D average in panel C as a function of the radial distance from the protein boundary. (E) Theoretically predicted height profile of the proximal leaflet as a function of the distance from the protein boundary at different slope angles. (F) Propagation length *L*_eff_ as a function of the complex-leaflet contact angle.

To compare the model predictions with experimentally observed membrane deformations, we analyzed a previously obtained cryo-EM 2D class average of membrane-embedded *Hs* CAV1_ext_ complexes (*63*). *Hs* CAV1_ext_ contains a C-terminal *β*-strand extended to match the length of the *Sr* caveolin *β*-strand, thereby lengthening the central *β*-barrel (*63*). Importantly, this extension did not impair complex assembly or membrane bending, and *Hs* CAV1_ext_ rescued caveolae biogenesis in caveolin-deficient mammalian cells (*63*). Particles contributing to this average yielded a 3D structure showing that membrane-embedded *Hs* CAV1_ext_ adopts a conical disc shape, rather than the flat disc observed in detergent-solubilized *Hs* CAV1 complexes (*63*). Although the membrane signal was subtracted during the 3D reconstruction, the 2D class average retains the profile of the surrounding bilayer (Fig. 6C). We used this average to quantify membrane deformation and extract more details (e.g., slope angle) about the bilayer structure around the embedded complex.

To do this, we first identified the main axes of the *Hs* CAV1_ext_ complex and computed the Sato ridge map of the image, which traces all continuous structures in it. From the Sato ridge map we identified the outer leaflet on either side of the complex (labeled as A and B in Fig. 6C). That allowed us to trace its density and compute the slope of the leaflet relative to the main protein axis (see SI Appendix, Section 3.2 for detail descriptions). Depending on the length of the outer leaflet segment, the slope angle gradually increased with distance along the outer leaflet, with a steeper increase beyond ∼ 1.2–1.5 nm (Fig. 6D). Notably, at 1.35 nm from the protein we found the slope to be -24.2 ± 0.57 degrees in excellent agreement with the -24.4 ± 0.8 degrees calculated from the simulation of *Hs* CAV1 at 1.4 nm from the protein surface (Table 1).

We next used multiple slope angles (contact angles) estimated from the cryo-EM 2D average to examine how the experimentally observed complex geometry affects membrane bending (Fig. 6E). For a fixed conical angle, increasing the magnitude of the slope angle |*θ*| leads to larger membrane deformation, demonstrating that complex-leaflet contact angle can strongly influence curvature generation. The corresponding propagation lengths for different contact angles are shown in Fig. 6F. We find that complexes with larger slope-angle magnitudes induce membrane deformations that propagate over longer distances. Together, these results suggest that both the shape of the complex and complex-lipid interfacial interactions (contact angle) likely play important roles in determining the magnitude and spatial extent of complex-induced membrane curvature.

## Discussion

In this study, we analyze how the disc-shaped *Hs* CAV1 complex induces membrane deformation using a continuum theory (*75*–*79*). The present theoretical model provides a framework to investigate the membrane perturbation profile around a *Hs* CAV1 complex and allows us to identify the geometric factors of the disc architecture and its interactions with the lipid bilayer that control curvature generation. The results predict that membrane curvature is generated by the interplay between parameters of the caveolin disc and its coupling to the surrounding lipids. While the hydrophobic thickness of the caveolin disc primarily governs local membrane thickness adaptation, the shape of the disc and the disc-leaflet contact angle provide effective control over the direction and spatial propagation of membrane bending. This geometric coupling allows either changes in the disc architecture or its interaction with lipids to alter the resulting membrane morphology. By integrating theoretical modeling, molecular dynamics simulations, and cryo-EM structures of caveolin structures from three species, we show that differences in the disc shape and disc-leaflet contact angle account for their contrasting membrane bending behaviors observed by cryo-ET analysis. Furthermore, the leaflet height profiles obtained from theoretical predictions qualitatively agree well with MD simulations. Analysis of cryo-EM images of membrane-embedded *Hs* CAV1_ext_ complexes shows good agreement between contact angles measured experimentally and those obtained from simulations. These findings clarify how individual *Hs* CAV1 complexes deform membranes and provide a biophysical framework for understanding how disc geometry and protein-lipid interactions govern membrane curvature generation.

In the present model, we assume that the contact angle characterizes how the proximal leaflet interacts with the surface of the *Hs* CAV1 disc and determines the slope imposed on the membrane at the complex boundary. Thus, the ability of a *Hs* CAV1 complex to generate membrane curvature may depend on the strength and nature of the disc’s interaction with the surrounding lipids. This interpretation is consistent with recent structural and experimental studies showing that residues within the IMD, which spans both the spokes and the rim of the caveolin disc, contribute to interactions with lipids in the surrounding cytoplasmic leaflet (*63*). For example, although *Sp* and *Sr* caveolin complexes share the overall architecture of *Hs* CAV1 complex, they do not induce membrane curvature or support caveolae formation under the conditions examined (*63*). These differences have been attributed to the absence of specific rim residues that promote favorable interactions with lipid headgroups in the cytoplasmic leaflet (*63*). Thus, we propose that the collective effects of these rim residue-mediated protein-lipid interactions can be represented in the continuum model by an effective disc-leaflet contact angle. Changes in the strength of interactions between caveolin rim residues and lipid headgroups could modify this angle and influence the magnitude and direction of membrane bending. This change in the boundary condition would alter both the deformation of the proximal leaflet and its spatial extension into the surrounding membrane. This proposed link between molecular interactions at the disc rim with the surrounding lipids and the effective contact angle provides a testable mechanism for caveolin-mediated membrane deformation, with potential implications for caveolae biogenesis.

In addition to disc-lipid interactions, the overall shape of the disc, whether flat or conical, is another important factor responsible for shaping membrane architecture. Recent AF predictions and MD simulations suggested that caveolin complexes could adopt a funnel-like conformation, with the membrane-facing surface bowing inward toward the center of the complex (*58, 74*). Consistent with this prediction, single-particle cryo-EM studies experimentally revealed a funnel-shaped architecture in the context of the membrane (*63*). This curved membrane-facing surface has been associated with local thinning of the adjacent lipid leaflet (*63*), which we describe using the hydrophobic thickness of the disc in our model. The cryo-EM structure of *Hs* CAV1_ext_ complex embedded in membranes supports our prediction that a conical-shaped disc with its wider end directed toward the cytoplasm favors membrane bending toward the cytoplasmic side. Importantly, the preferred bending direction can be modulated by the disc-leaflet contact angle, indicating that the disc shape and interfacial interactions act cooperatively to determine membrane deformation. Once the bending direction is established, hydrophobic mismatch can further regulate the local membrane thickness, leading to leaflet thinning or thickening, depending on the hydrophobic thickness of the disc. Such thickness adaptation may be facilitated by differences between flat and conical disc conformations, which could influence the extent of leaflet thinning. However, this possibility remains speculative as the model treats the conical angle and hydrophobic thickness as independent parameters. These findings also suggest a feedback mechanism in which membrane deformation and caveolin conformation reinforce one another, a testable hypothesis requiring further analysis. Experimental cryo-EM *Hs* CAV1 complex structures reveal a flat disc in detergent and a conical disc in membranes (*63*), but do not establish that the complex transitions between these conformations. All-atom MD simulations likewise indicate that the *Hs* CAV1 complex can adopt a conical geometry associated with a volcano-like membrane morphology (*70, 71*). Similar cone-like conformations and localized membrane curvature have been reported in additional atomistic MD simulations (*72*). Together, these findings suggest a potential role for complex geometry in membrane remodeling. However, whether the conical conformation is intrinsic to the complex or induced and stabilized by membrane interactions, whether transitions between flat and conical states occur, and whether complex conformation drives membrane bending remain open questions requiring further experimental investigation.

Overall, although these results show the effectiveness of the present model as a tool to predict how caveolin complexes impose curvature as they sit in membranes, we acknowledge some limitations of our model. In the present model, we focus on how a given caveolin disc geometry and its interaction with the proximal leaflet generate membrane curvature, rather than on how membrane association drives changes in complex conformation. The structural features of caveolin complexes are related to the geometrical parameters in our model. Specifically, the overall structure of the complex is represented by the conical angle *ϕ*. The contact angle *ψ* characterizes the interaction between the complex and the proximal leaflet of the membrane and, therefore, captures the influence of complex-lipid interactions on membrane bending. The hydrophobic thickness is denoted by *L*, which characterizes the hydrophobic mismatch between the complex and the surrounding membrane. Moreover, our model is restricted to small-length-scale deformations because the Monge gauge parameterization requires the membrane to remain a single-valued height function without overhangs for membrane configurations. Accordingly, we focus here on an individual caveolin complex to produce membrane deformation and induce membrane curvature. To account for the formation of large, 50–100 nm-scale invaginations characteristic of caveolae in the plasma membrane, collective action of multiple *Hs* CAV1 complexes is likely required. Recent experimental and theoretical studies provide support for such collective mechanisms. For example, a theoretical model developed by Barnoy et al. argues that multiple caveolin discs embedded in a membrane leaflet can generate curvature through differential contact energies, causing elastic stresses that induce kinks at the disc boundaries (*62*). Their model explicitly incorporates multiple caveolin discs to capture the qualitative features of large-scale membrane curvature and allows kink profiles along the disc boundaries. Beyond local membrane kinking, several studies have proposed that assembled caveolin complexes form a polyhedral caveolar coat (*7, 20, 57, 81, 82*). However, recent observations of *h*-caveolae, membrane invaginations induced by expressing *Hs* CAV1 in the inner membrane of *E. coli*, challenge this interpretation (*63*). These caveolin-enriched structures resemble mammalian caveolae in size, with diameters of approximately 50–100 nm. They generally have rounded or spherical shapes with smooth membranes, despite containing multiple *Hs* CAV1 complexes. Flat membrane segments are rarely observed, and the complexes do not form a regular polyhedral arrangement (*63*). Another complementary example of collective caveolin-1 function was provided by a recent bottom-up coarse-grained model, which showed that CAV1 complexes can self-organize into clusters and collectively generate pronounced large-scale membrane invaginations (*83*). These studies suggest that although an individual CAV1 complex can serve as a fundamental unit for local curvature generation, the formation of mature caveolae would require cooperative interactions and collective organization among multiple CAV1 complexes. The multiscale approach adopted in the present work provides a general framework for approaching these systems as well, starting from coarse-grained MD simulations and then using outputs from those simulations to inform continuum scale models.

Under elevated membrane tension or mechanical stress, caveolae can undergo rapid, reversible flattening accompanied by dissociation of the cavin coat, while CAV1 remains embedded in the plasma membrane (*29, 84*). CAV1 scaffolds exhibit increased lateral diffusion following caveolar disassembly and participate in regulating signaling pathways, including endothelial nitric oxide synthase (eNOS) signaling (*29*). Upon tension release, caveolae can reassemble as cavins reassociate with the membrane and EHD2 stabilizes the caveolar neck (*29, 84*). This dynamic, multicomponent organization enables caveolae to buffer membrane tension while coordinating other cellular functions. Extending the present model beyond an individual Hs CAV1 complex to incorporate the collective organization of multiple caveolin complexes, contributions from cavins and EHD2, and tension-dependent assembly and disassembly would provide a more comprehensive framework for understanding the mechanics of caveolae biogenesis and remodeling.

## Data, Materials, and Software Availability

The code is available on https://github.com/RangamaniLabUCSD/Curvature-generation-capability-of-caveolin-1.git. All other data are included in the manuscript and/or SI Appendix.

## Acknowledgments

We thank Dr. Emmet A. Francis for his fruitful discussions and thoughtful feedback on this manuscript. This work was supported by NIH NIGMS R35GM158446 to P.R., 1R01GM151635 to A.K.K., and 1R01HL168258 to A.K.K. and M.D.O.. S.A. acknowledges partial support from DFG (grant 570692780) and the State of Saxony (grant 100806644).

## Declaration of Interests

P.R. is a consultant for Simula Research Laboratories in Oslo, Norway and receives income. The terms of this arrangement have been reviewed and approved by the University of California, San Diego in accordance with its conflict-of-interest policies. All other authors declare no conflict of interest.

## Supporting Information Text (SI)

### 1 Combined effect of complex shape and complex-leaflet contact angle on local membrane deformation

Here we examine how complex shape and the complex-leaflet contact angle jointly govern the direction and magnitude of membrane bending. In the case of a downward-pointing conical complex, i.e., *ϕ* = − *π/*6, we examined the membrane height profile as a function of the radial distance from the protein-membrane interface for a sequence of fixed contact angles *ψ*. As shown in Fig. S1A, at a relatively small contact angle (*ψ* = *π/*3), the embedded caveolin complex induces a deformation in which the membrane bends toward the cytoplasm. Upon increasing the contact angle to a certain value, *ψ* = 2*π/*3, the induced height deformation vanishes (*θ* = 0), except for a localized thinning deformation near the complex-membrane interface at *r* = *R*_0_ (Fig. S1B). Further increasing the contact angle reverses the direction of membrane bending, resulting in an outward deformation of the leaflet (Fig. S1C). We next consider an upward-pointing conical complex with *ϕ* = *π/*6. At large contact angle, the complex also causes outward membrane bending (Fig. S1D). As the contact angle decreases, however, the magnitude of the complex-induced height deformation becomes progressively smaller and nearly vanishes at *ψ* = *π/*3 (Fig. S1E). Upon further decreasing the contact angle, the direction of membrane bending reverses, such that even the upward-pointing conical complex can induce the leaflet to bend toward the cytosolic side (Fig. S1F). These results demonstrate that the direction of complex-induced membrane bending is determined by the combined effects of complex shape and the complex-leaflet contact angle.

**Figure S1:**
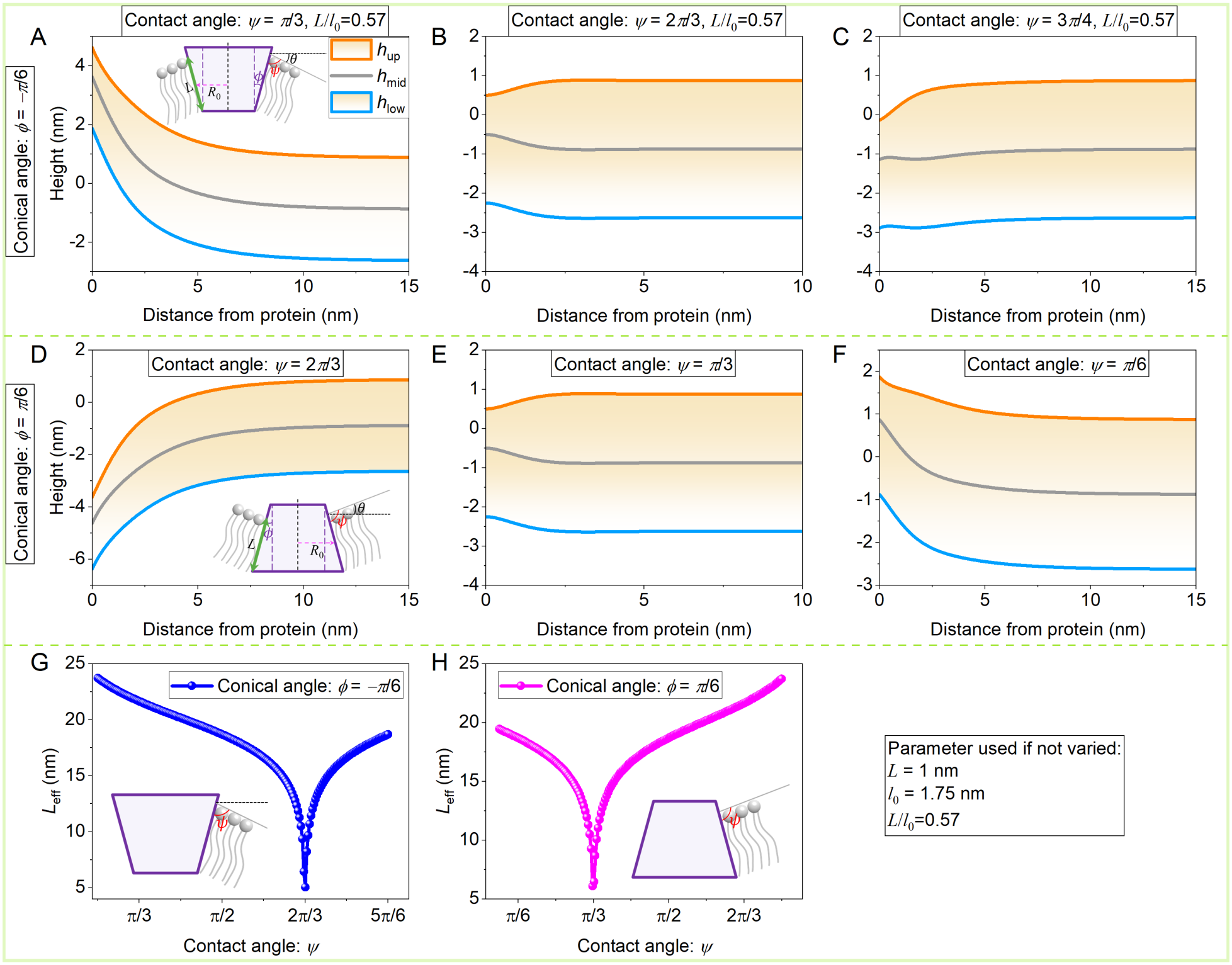
Combined effect of protein shape and leaflet-protein contact angle on membrane deformation. Membrane profiles for different contact angles (A) 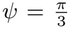, (B) 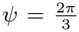 , and (C) 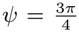, with the conical angle fixed at 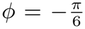 . Membrane profiles for different contact angles (D) 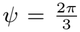 , (E) 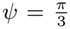, and (F) 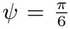 with the conical angle fixed at 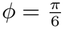. Propagation length *L*_eff_ as a function of the contact angle *ψ* for conical angles (G) 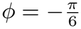 and (H) 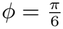.

Finally, we quantify the spatial extent of the membrane deformation by plotting the propagation length against the contact angle for different conical angles, as shown in Figs. S1G and S1H. For inward membrane bending, *L*_eff_ decreases monotonically with increasing contact angle, whereas for outward bending, *L*_eff_ increases with increasing contact angle. A comparison of the symmetry axes further shows that the transition between inward and outward bending occurs at different contact angles depending on the complex shape (Fig. S1G–H). Specifically, downward-pointing conical complexes require a larger contact angle to reverse the bending direction, whereas upward-pointing conical complexes undergo this transition at a smaller contact angle. Together, these results demonstrate that complex shape and the complex-leaflet contact angle act cooperatively to determine the direction, magnitude, and spatial extent of complex-induced membrane deformation. The resulting membrane protrusion is therefore governed by the combined effects of the conical angle *ϕ* and contact angle *ψ*, providing a geometric mechanism for regulating membrane curvature generation.

### 2 Numerical parameters

**Table S1:**
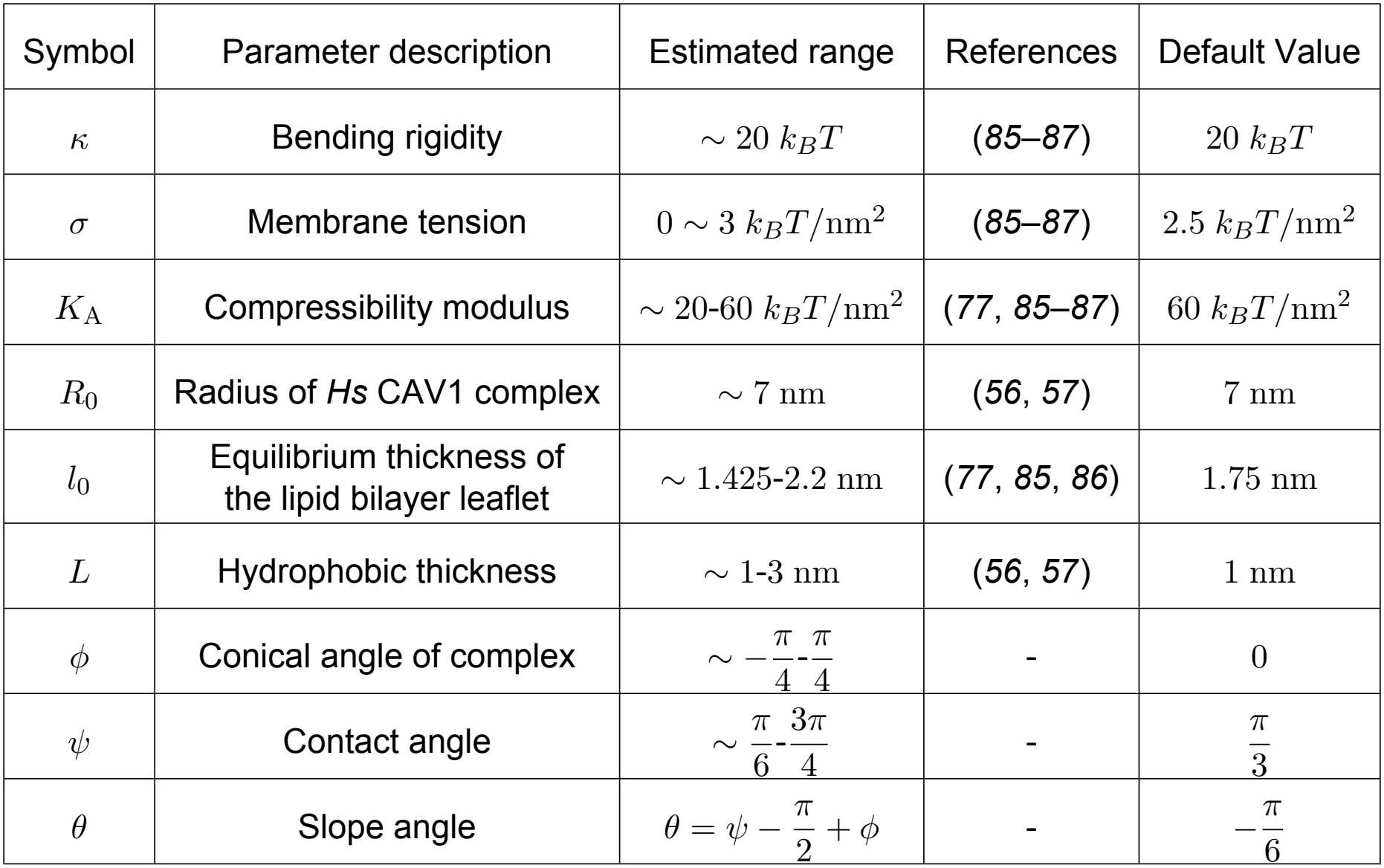
Table of model parameters.

| Symbol | Parameter description | Estimated range | References | Default Value |
|---|---|---|---|---|
| *κ* | Bending rigidity | ∼ 20 *k<sub>B</sub>T* | (*85–87*) | 20 *k<sub>B</sub>T* |
| *σ* | Membrane tension | 0 ∼ 3 *k<sub>B</sub>T*/nm<sup>2</sup> | (*85–87*) | 2.5 *k<sub>B</sub>T*/nm<sup>2</sup> |
| *K*<sub>A</sub> | Compressibility modulus | ∼ 20-60 *k<sub>B</sub>T*/nm<sup>2</sup> | (*77*, *85–87*) | 60 *k<sub>B</sub>T*/nm<sup>2</sup> |
| *R*<sub>0</sub> | Radius of *Hs* CAV1 complex | ∼ 7 nm | (*56*, *57*) | 7 nm |
| *l*<sub>0</sub> | Equilibrium thickness of the lipid bilayer leaflet | ∼ 1.425-2.2 nm | (*77*, *85*, *86*) | 1.75 nm |
| *L* | Hydrophobic thickness | ∼ 1-3 nm | (*56*, *57*) | 1 nm |
| *ϕ* | Conical angle of complex | $\sim -\dfrac{\pi}{4}$-$\dfrac{\pi}{4}$ | - | 0 |
| *ψ* | Contact angle | $\sim \dfrac{\pi}{6}$-$\dfrac{3\pi}{4}$ | - | $\dfrac{\pi}{3}$ |
| *θ* | Slope angle | $\theta = \psi - \dfrac{\pi}{2} + \phi$ | - | $-\dfrac{\pi}{6}$ |

Note that the membrane tension used in our numerical calculations is higher than the typical range for mammalian cell. We chose this elevated tension to assess and compare the curvature-generating capabilities of the three caveolin species under conditions relevant to study of *Hs* CAV1 expressed in *Escherichia coli*, whose membrane tension differs from that of mammalian cell (*63*). To demonstrate that the overall trends persist at lower membrane tension, we calculated the predicted leaflet deformation profiles and the mean curvature of the proximal leaflet midsurface for *Hs* CAV1 complex (7SC0), *Sp* caveolin complex (9DN0), and *Sr* caveolin complex (9DN1), as shown in Fig. S2. The results exhibit trends similar to those shown in Fig. 5, indicating that our conclusions remain robust at lower membrane tension.

**Figure S2:**
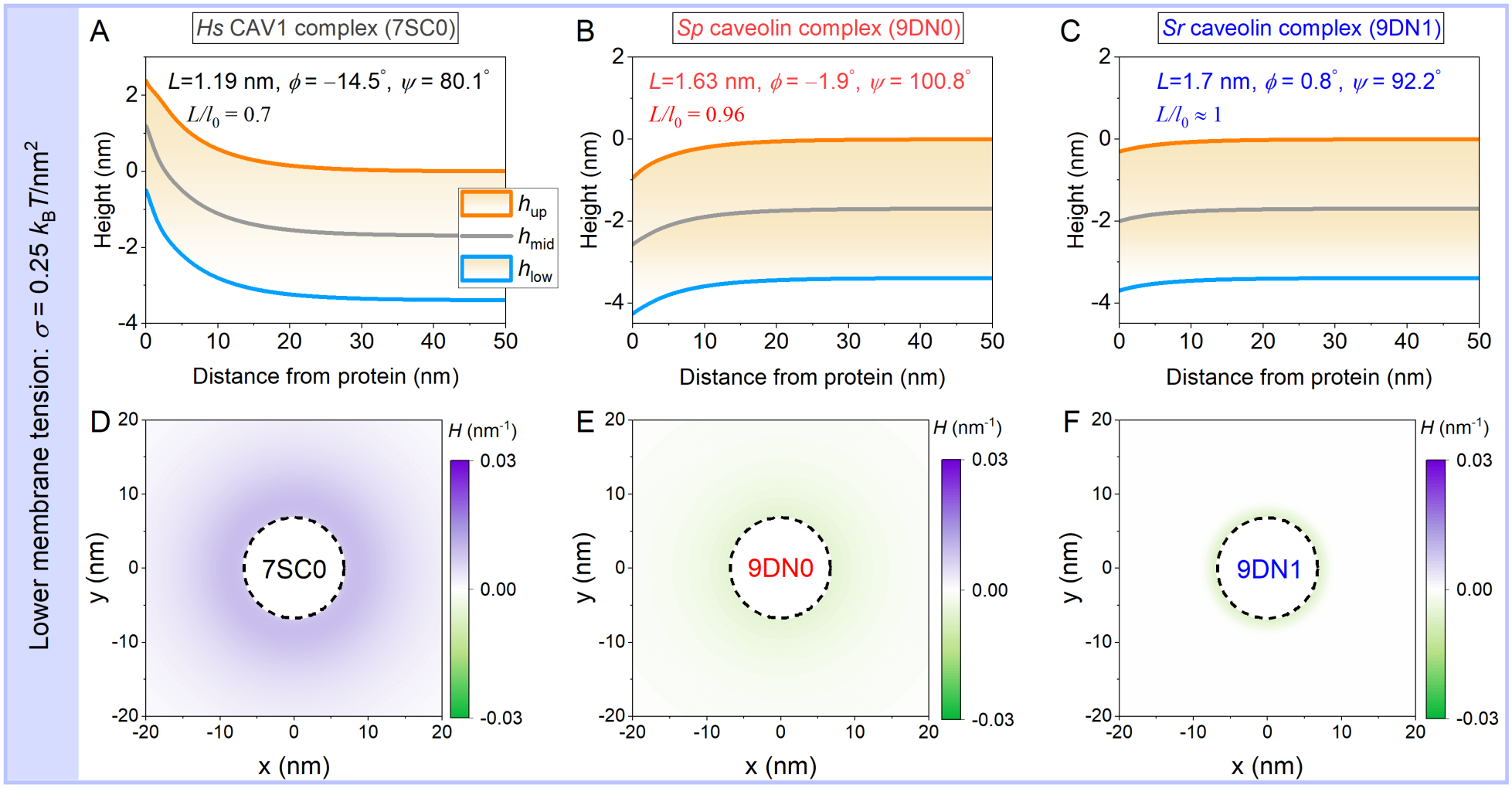
Distinct membrane-bending capabilities of three caveolin complexes at lower membrane tension (*σ* = 0.25 *k*_*B*_*T/*nm^2^) compare to Fig. 5. (A)–(C) Membrane height profiles as a function of the radial distance from the protein boundary predicted by the theoretical model for the three protein variants: (A) *Hs* CAV1 complex (7SC0), (B) *Sp* caveolin complex (9DN0), and (C) *Sr* caveolin complex (9DN1), respectively. (D)–(F) Contour maps of the mean curvature of the proximal leaflet midsurface *h* corresponding to the three caveolin complexes.

**Table S2:**
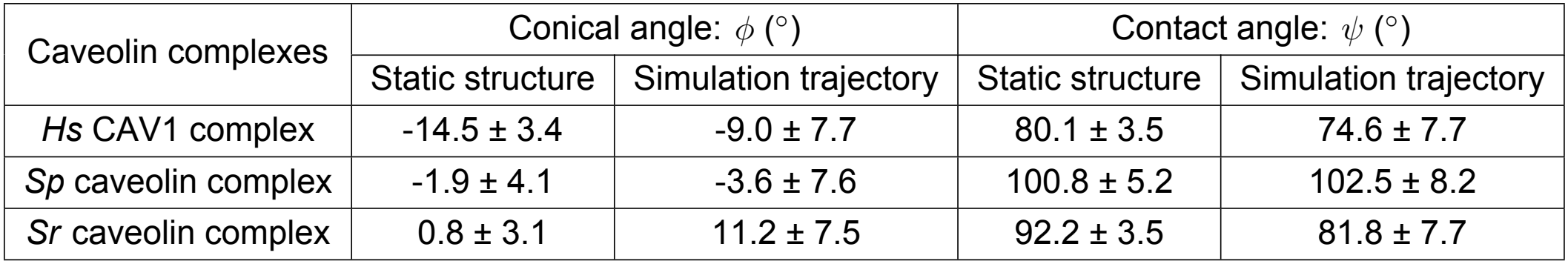
Comparison of the conical angle and contact angle of *Hs, Sp*, and *Sr* caveolin complexes measured from static structure and obtained from MD simulations by averaging over the trajectory.

Based on the relation *θ* = *ψ* − *π/*2 + *ϕ*, the static structures and simulation trajectories result in consistent estimates of the slope angle for the three caveolin complexes: -24.4° ± 0.8°, 8.9° ± 3.2°, and 3.0° ± 1.7°, respectively.

## 3 Methods

### 3.1 Molecular dynamics

#### Systems construction and simulation details

We used the structures and simulation trajectories of the complexes *Hs* CAV1, *Sp* caveolin and *Sr* caveolin conducted for a previous study (*61, 63*). The complexes were taken from cryo-EM data (*63*), which did not include the N-terminal region, and we used charged terminal end caps for the protomers. Each complex was placed in a POPC-only bilayer, where the distal leaflet had 2965 lipids and the proximal leaflet had a varying number of lipids (Table S3). The complex-bilayer systems were in a coarse-grained representation using the Martini v.2 force-field and Elnedyn elastic network (*88*). Each system was built with a hydration layer of thickness 75 Å on each side together with 0.15 M NaCl. All simulations were run with Gromacs 2022.5 (*89*). Following equilibration, three replicas for each complex was run for 8 *µ*s each for the *Hs* CAV1 and *Sp* caveolin replicas and for 14 *µ*s each for the *Sr* caveolin replicas. All simulations used a v-rescale thermostat and the semiisotropic Parrinello-Rahman barostat at a temperature of 310.15 K with a timestep of 20 fs.

**Table S3:** Number of lipids in the proximal and distal leaflet, total number of water molecules and total number of atoms in the simulations for each system *Hs* CAV1, *Sp* caveolin and *Sr* caveolin.

| System | #Lipids proximal leaflet | #Lipids distal leaflet | #Water molecules | #Total atoms |
|---|---|---|---|---|
| *Hs* CAV1 | 2789 | 2965 | 266320 | 344796 |
| *Sp* caveolin | 2781 | 2965 | 269236 | 347546 |
| *Sr* caveolin | 2787 | 2965 | 286087 | 365308 |

Harmonic restraints were applied pairwise across all protomers for residues ASN173 and GLU177 in *Hs* CAV1, residues ILE143 and SER151 in *Sr* caveolin and residues LEU220 and GLU230 in *Sp* caveolin to preserve the structure of the central beta-barrel. This was done using umbrella pulling with the Gromacs pull-code using a pull rate of 0.0 nm/ps and a force constant of 1000 kJ mol^−1^ nm^−1^.

#### Angle calculation

The conical angle *ϕ* was calculated from the static cryo-EM complex .pdb structures. First, all atoms of the structure were binned along the axis through the beta-barrel with bin widths of approximately 2 Å. As the angle is defined by only the outer boundary of the protein structure, we then filter out any atoms not belonging to the furthest 10% distances from the protein center of mass in each bin. A linear fit was then performed on these filtered bins, restricted to bins between distances -12 to 10 Å to the protein center of mass, from which the angle is calculated. The error is calculated from first-order error propagation of the slope fit uncertainty.

For the slope angle *θ* we start by calculating the *z*-position of protein-proximal leaflet contact as the average *z*-position of any proximal leaflet PO4 beads within 8 Å of the protein. The proximal leaflet PO4 beads are then binned radially out from the protein with bin widths 4 Å, each bin containing at least 10 PO4 beads. The *z*-position of each radial bin is then taken as the mean *z*-position of all PO4 beads in that bin. The slope angle is then calculated from a linear fit of the *z*-positions of all bins within a radial distance of 14 Å from the protein boundary. The reported angle is the mean and standard error calculated from three independent replicas.

#### *Calculating h*_+_

To calculate *h*_+_ we start by binning all proximal leaflet PO4 beads radially out from the protein boundary, with a bin resolution of 2 Å. To ensure that there is no artifact in the height field from total bilayer tilt, we fit and subtract a mean surface over all bins for each frame. The *z*-position of each bin is then taken as the average *z*-position of all PO4 beads in that bin. Finally, the average height of the outer 10 Å bins from the protein boundary is subtracted from every bin height such that the heights are relative to outer baseline. The reported heights and errors are means and standard error calculated from three independent replicas.

### 3.2 Single particle cryo-EM data processing of *Hs* CAV1 complex embedded in membranes

The angle *θ* between the caveolin disc and outer leaflet of the lipid membrane on the both sides was estimated from 2D cryo-EM class average of a sideview (pixel size 0.83 Å, Fig. S3, Left). First, raw pixel intensities were normalized to 0–1 by scaling the 0.5th and 99.9th percentiles to 0 and 1. The intensity values outside this range were clipped. Then the image was lightly smoothed with a Gaussian filter (Σ = 1 pixel) and a Sato-ridge filter (Gaussian scales Σ = 2, 3, 4 pixels, Fig. S3, right) was used to convert features of the protein and membrane leaflets into high-contrast thin ridges. As the caveolin disc is the brightest object in the image, a principal axis was estimated from the largest connected component among the top 2.5% brightest pixels. The protein major axis (cherry-colored in Fig. S4) was drawn parallel to the principal axis and centered and tilted to maximize mirror symmetry. The disc center was estimated from the symmetry axis, a line perpendicular to the protein major axis (purple in Fig. S4) that showed the highest correlation score (0.998). Then the protein disc was masked to prevent the membrane tracking algorithm from entering the core of the protein. The outer leaflet was traced in 2-pixel increments (0.17 nm) and initial candidate points were selected based on ridge intensity as well as the intensity of a corresponding partner point in the inner leaflet (Fig. S5). Dynamic programming was used to trace the optimal path with constraints that limited change in direction to 12° per step and prevented any abrupt variations in bilayer thickness. This trace was smoothed by fitting it in a spline and resampled at an interval of 0.17 nm. Each point was aligned with the local ridge maximum within ±0.5 nm in direction perpendicular to the fitted spline, with shifts between neighboring points limited to one pixel. Next, the raw pixel intensity value at each point was averaged within a 2-pixel radius for further analysis. First three points from each end of the trace were excluded due to larger intensities from the protein signal (Fig. S6) and the first remaining point from the trace was assigned as d=0 nm. A straight line was fitted cumulatively to all trace points from d=0 nm up to each position d. The angle *θ* between the fitted line along the outer leaflet trace and the protein major axis was calculated for each side (Fig. S7). The angles for both sides of the protein and their mean were plotted, with the fit uncertainty represented as a shaded band (Fig. 6D).

**Figure S3:**
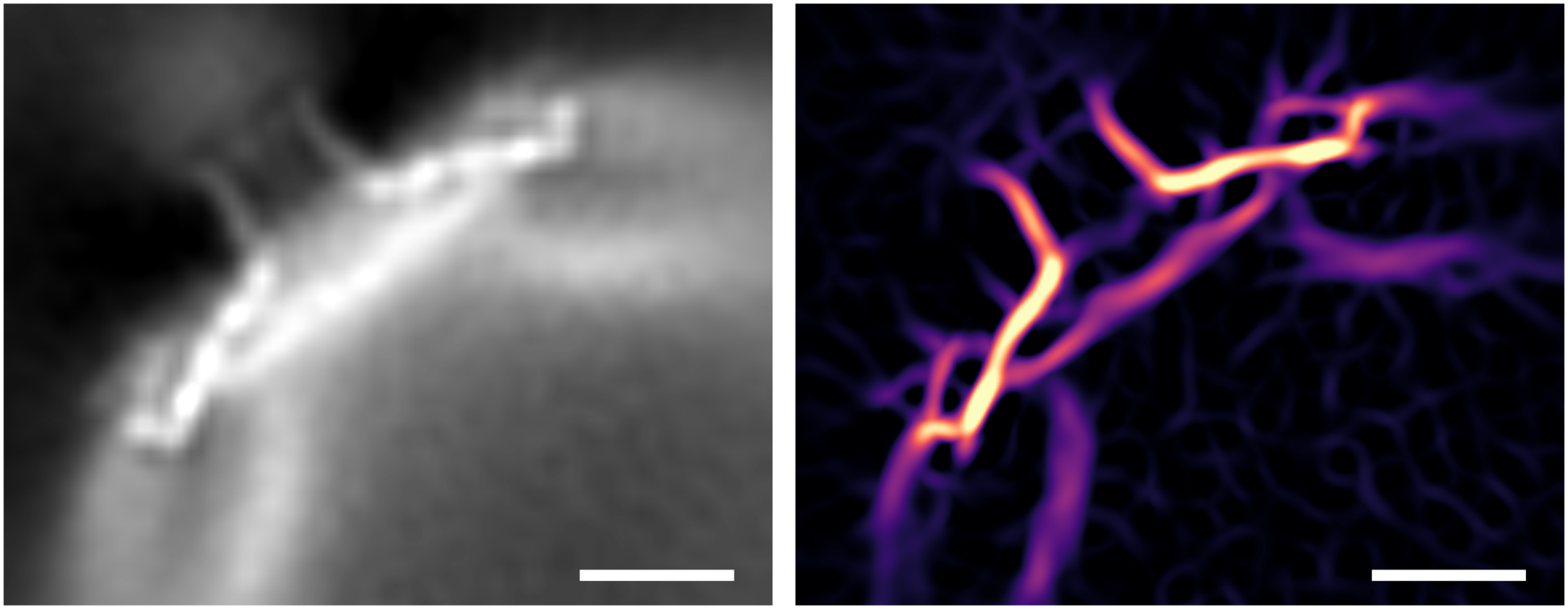
Left: 2D cryo-EM class average of a side view of the caveolin assembly in a lipid membrane. Right: Sato ridge map of the image (Gaussian scales Σ = 2, 3 and 4 px). Scale bars, 5 nm.

**Figure S4:**
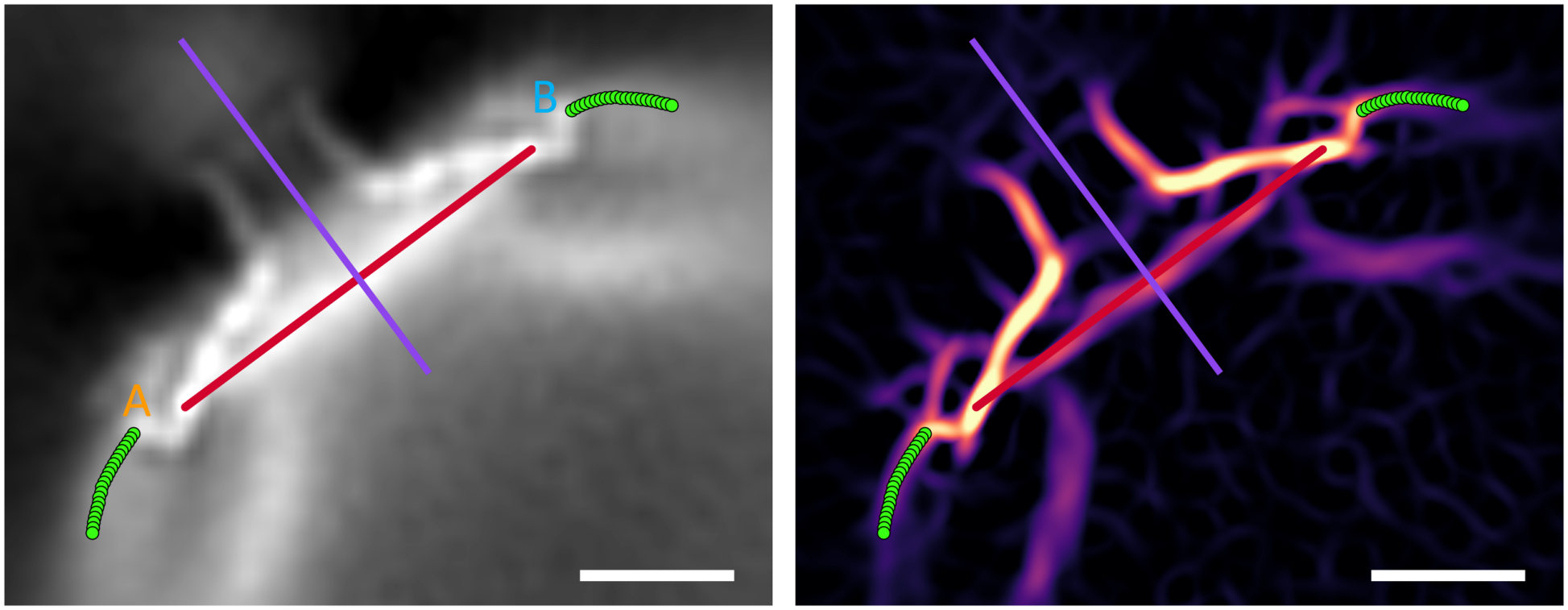
The protein major axis (cherry) parallel to the caveolin disc. The perpendicular line (purple) is the mirror-symmetry axis through the disc center. Green points represent the detected outer leaflet on side A (lower left) and side B (upper right). These point are spaced 2 pixels or 0.17 nm apart. Scale bars, 5 nm.

**Figure S5:**
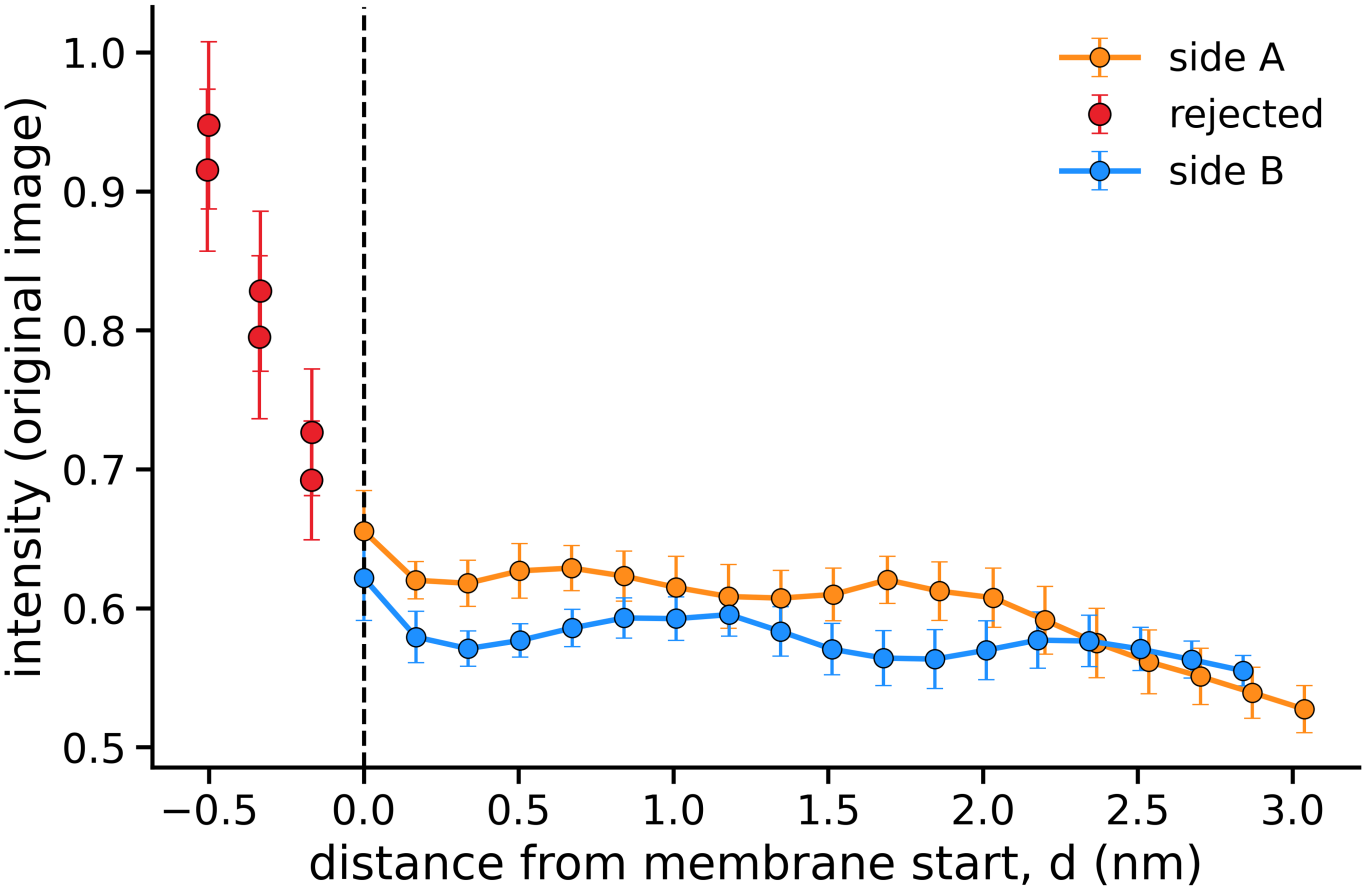
Average intensity within 2 pixel radius for each point is plotted against distance, d for side A (orange) and side B (blue). Error bars show the standard deviation. The first three points (red) on each side had higher intensity and were excluded due to mixing of higher protein signal. The dashed line is taken as the membrane starting point, d = 0.

**Figure S6:**
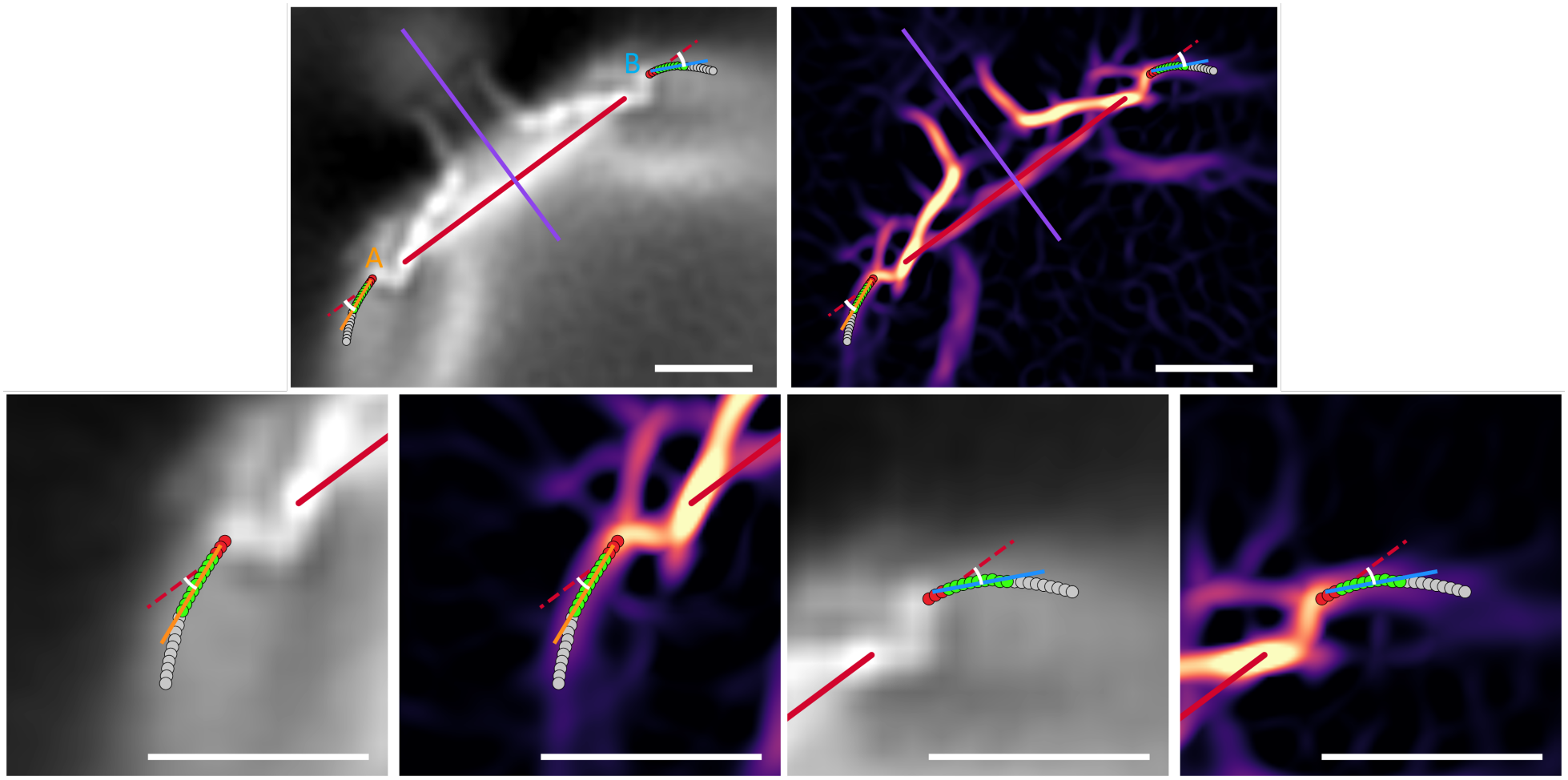
Angle between the outer leaflet and the complex. A straight line was fitted from the first point d=0 nm and all points up to d = 1.35 nm (green, 9 points per side). Orange side A and blue side B. The angle *θ* between protein major axis and the fitted line: *θ*_A_ = 22.2 ± 0.3° and *θ*_B_ = 26.3 ± 1.1°. Grey points are beyond the fitting range and red points were excluded (Fig. S5). Scale bars, 5 nm. Zoomed in side A, left and side B right.

**Figure S7:**
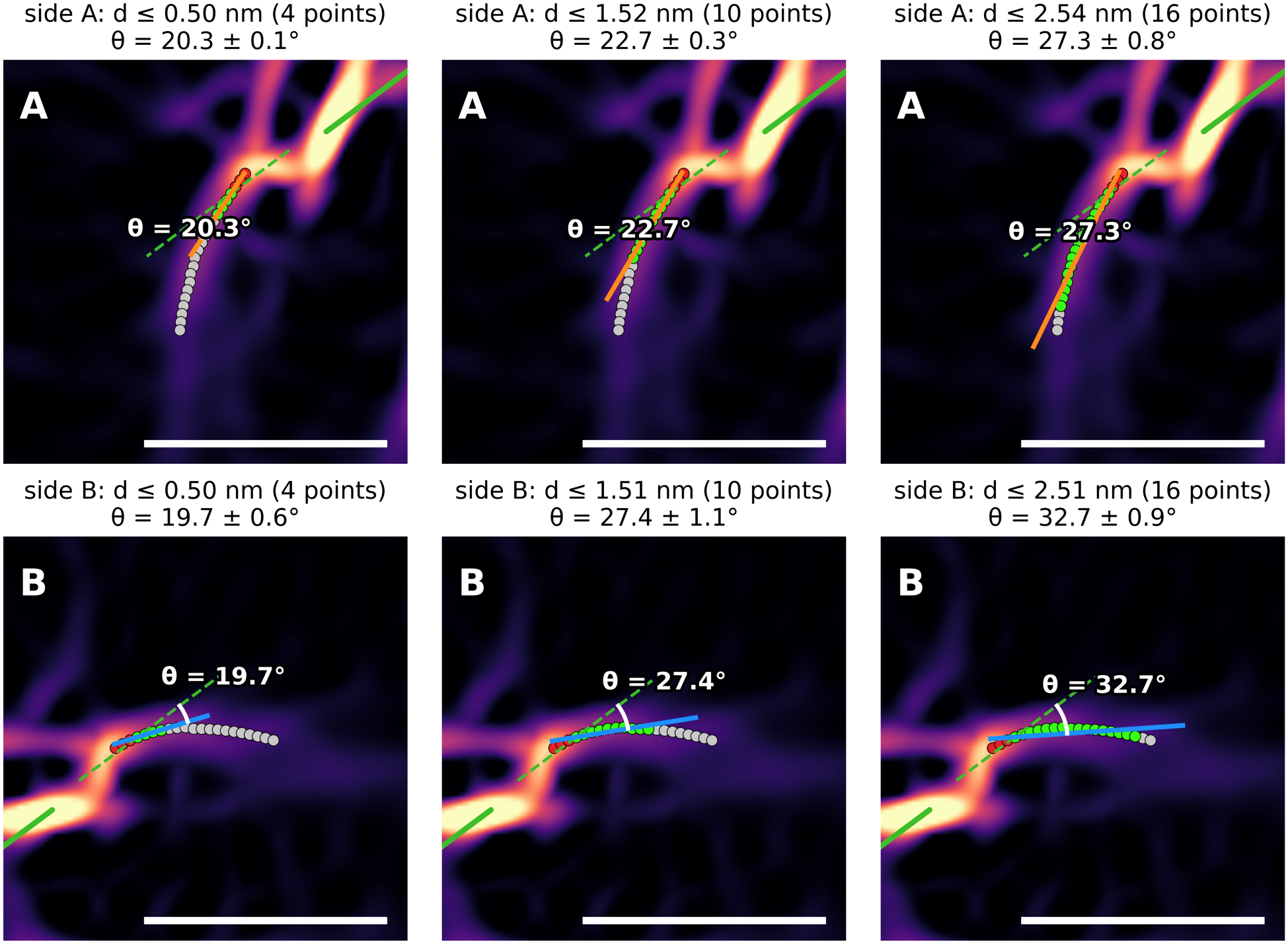
The angle *θ* increases with distance from the protein.

## Notes

### Competing Interest Statement

The authors have declared no competing interest.

